# Interleukin-17 Receptor A localization and the effects of interleukin-17A on neuronal morphogenesis

**DOI:** 10.64898/2026.12.30.777654

**Authors:** Kentaro Itagaki, Kenyu Nakamura, Sae Sanaka, Asumi Kubo, Sara Kamiya, Yui Kurama, Momo Morikawa, Suguru Iwata, Yosuke Takei, Tetsuya Sasaki

## Abstract

Inflammatory cytokines have been implicated in altered brain development and the pathogenesis of neurodevelopmental disorders. However, the extent to which these cytokines directly influence neuronal morphology and thereby affect neural circuit formation remains poorly understood. Interleukin-17A (IL-17A) mediates several effects of maternal immune activation on the developing brain. To investigate its role in neuronal morphogenesis, the distribution of IL-17 receptor A (IL17RA) was examined in fetal mouse brain sections and primary neuronal cultures. In the fetal hippocampus, IL17RA was detected in most doublecortin-positive immature neurons in the CA1 region. In primary neuronal cultures prepared from embryonic mouse hippocampi, IL17RA immunoreactivity extended from neuronal somata along developing neurites to growth cones at neurite tips. At later stages, IL17RA was detected along dendrites and axons. The IL17RA and tau signals overlapped partially. To assess the morphological effects of direct IL-17A exposure independently of maternal immune activation, cultures received either IL-17A or control medium for 24 hours at four distinct developmental stages. In exploratory comparisons of individual neurons, IL-17A-treated neurons had more primary processes extending from the soma on days 2 and 4 in culture. On day 2, the median number of primary neurites was twice that in controls, and the mean area of the largest growth cone per neuron was 77% greater. On day 4, Sholl analysis revealed more dendritic intersections in treated neurons at radii of 15 and 20 µm from the soma center. On days 2, 4, 7 and 14, mean soma area, total process length and convex hull area (a measure of the spatial extent of neuronal processes) were greater in IL-17A-treated neurons. At each stage, this pattern was observed in all three culture preparations examined. On day 14, mean dendritic convex hull area was 72% greater in treated neurons, whereas the median number of primary dendrites was seven in both groups. These findings identify growth cones as potential sites of IL-17A action and link brief cytokine exposure to the early organization of primary neurites and the spatial extent of dendritic arbors. Such changes in neuronal morphology could influence opportunities for synaptic contact during neural circuit formation.

**Graphical abstract:** 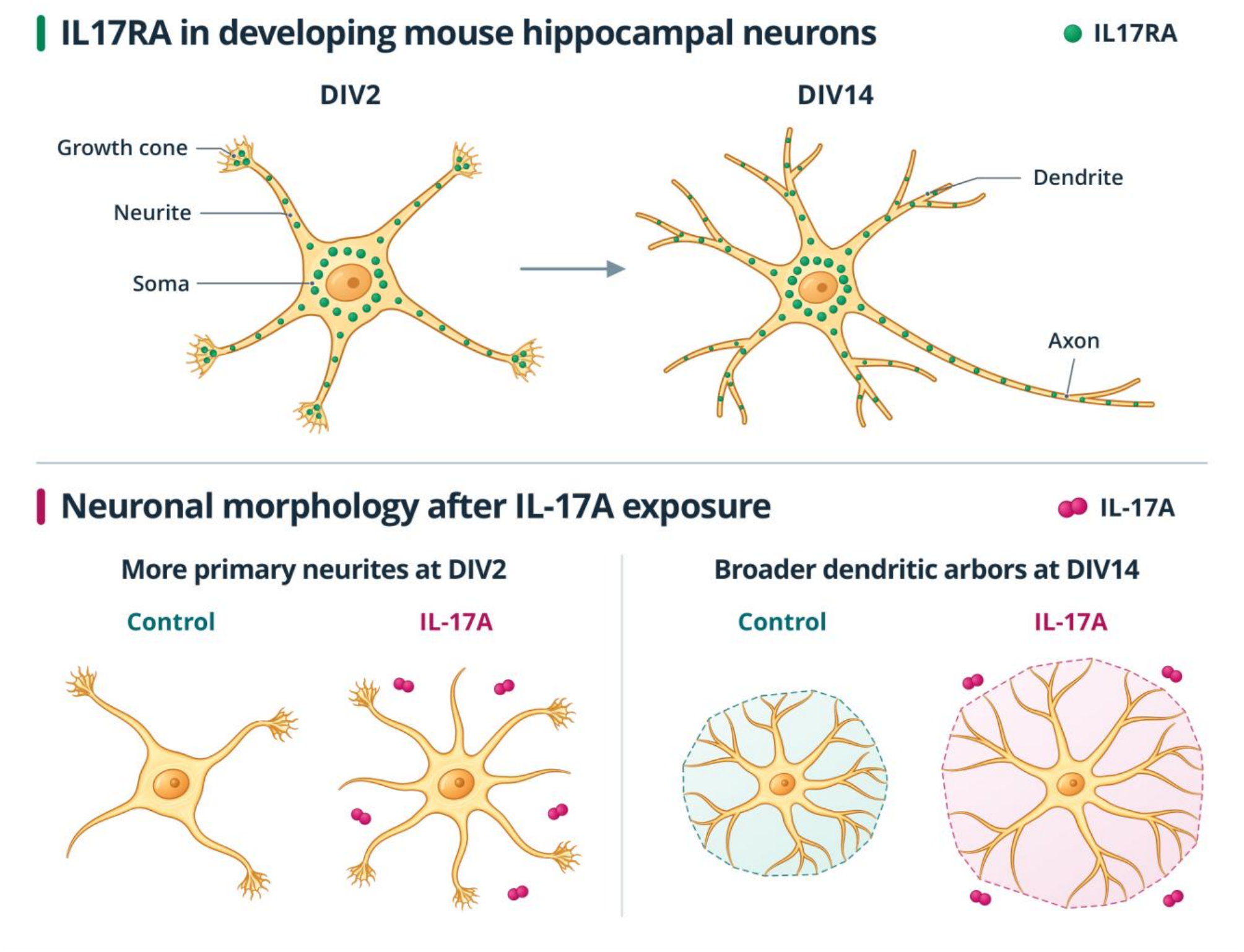

## Introduction

Inflammatory cytokines may influence brain development after maternal infection. In humans, maternal infection is associated with an increased risk of autism spectrum disorder in offspring [1]. In mouse models of maternal immune activation (MIA) [2], interleukin-17A (IL-17A) produced by maternal T helper 17 (Th17) cells contributes to focal abnormalities in cortical organization [3, 4]. In pregnant mice challenged with polyinosinic–polycytidylic acid [poly(I:C)], neutralization of IL-17A prevented reductions in hippocampal synaptic proteins in juvenile offspring [5]. How IL-17A influences the morphology of developing neurons remains unclear.

Studies in mice have linked immune signaling to changes in brain development and behavior. Intraventricular administration of IL-17A altered microglial distribution in the fetal mouse cortex [6]. In adult mice exposed to MIA *in utero*, an inflammatory challenge improved sociability through a mechanism requiring IL-17 receptor A (IL17RA) in somatosensory cortical neurons [7]. Separate studies of male mice overexpressing the Th17 regulator RORγt in T cells reported lower microglial density in the dentate gyrus [8] and an altered time course of locomotor activity in the light–dark box [9]. Hippocampal gene expression has also been profiled in this mouse line by bulk RNA sequencing [10]. Identifying which developing neurons express IL17RA can help pinpoint potential targets of IL-17A during neuronal morphogenesis.

Evidence for IL-17A signaling in the hippocampus comes from studies of synaptic plasticity in adult mice. IL-17A signals through a receptor complex containing IL17RA and IL-17 receptor C (IL17RC) [11]. Di Filippo et al. detected IL17RA in CA1 neurons and found that IL-17A impaired long-term potentiation in hippocampal slices from wild-type mice. No such impairment was detected in slices from IL17RA-deficient mice [12]. These findings raise the question of whether IL17RA is also present in immature CA1 neurons before birth.

Growing neurite tips are potential sites of IL-17A action. In cultured adult sympathetic neurons, Chisholm et al. detected IL17RA along neurites and in growth cones. Selective application of IL-17A to distal axons promoted neurite outgrowth [13]. Mapping IL17RA in developing hippocampal neurons could reveal how labeling is distributed among the soma, differentiating axons and dendrites, and neurite tips.

Primary process counts complement measurements of overall arbor extent. In cultured mouse hippocampal neurons, Liu et al. reported reduced total dendritic length and fewer Sholl intersections beyond 50 µm from the soma after exposure to recombinant IL-17 [14]. Neither measure reveals how many processes arise directly from the soma. A few long processes can have the same total length as many short ones. In Sholl analysis, a single primary process can cross several concentric circles centered on the soma before it branches. Higher proximal intersection counts may therefore reflect more primary processes even without additional branching.

The present study examined how brief exposure to IL-17A affects neuronal morphogenesis. In fetal mouse brain sections, IL17RA labeling was quantified in doublecortin (DCX)-positive CA1 neurons at embryonic day 18 in one litter exposed to maternal poly(I:C) and one control litter. In primary cultures prepared from embryonic mouse hippocampi, IL17RA was mapped from neuronal somata to neurite tips. Cultures received IL-17A or control medium for 24 h before fixation at 2, 4, 7 or 14 days *in vitro*. Measurements of soma and growth-cone area, primary and secondary process counts, Sholl profiles, total process length and convex hull area were used to relate the organization of processes near the soma to the spatial extent of the arbor.

## Results

### IL17RA and DCX are frequently detected in the same cells in fetal CA1

At embryonic day 18 (E18), double labeling for IL17RA and doublecortin (DCX) was assessed in hippocampal CA1 (Fig. 1A). Across three fetuses per litter, 69 double-positive cells were identified after maternal injection of phosphate-buffered saline (PBS) and 66 after poly(I:C). Among DCX-positive cells, the mean percentage labeled for IL17RA was 82.8 ± 2.4% in the PBS litter and 89.5 ± 1.4% in the poly(I:C) litter. Among IL17RA-positive cells, the mean percentages labeled for DCX were 89.0 ± 5.5% and 97.1 ± 1.5%, respectively (mean ± SEM across fetuses, Fig. 1B and Supplementary Table S3A). In every fetus, both percentages exceeded 75%.

**Figure 1.**
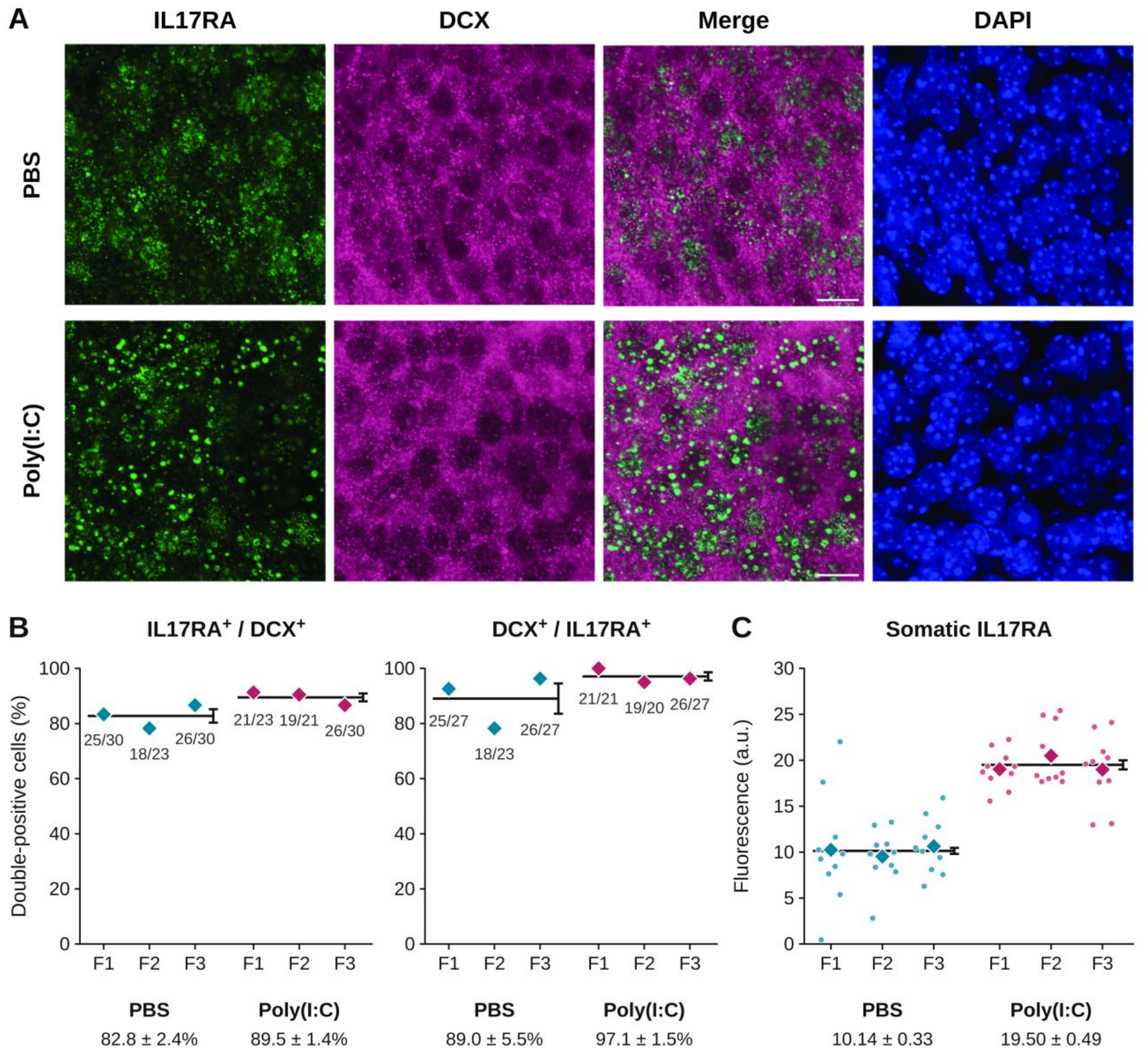
IL17RA labeling in hippocampal CA1 at embryonic day 18. **(A)** Representative Leica SP8 confocal images of fetal hippocampal CA1 after maternal treatment with PBS or poly(I:C). From left to right, the panels show IL17RA (green), doublecortin (DCX, magenta), the overlay of IL17RA and DCX, and DAPI (blue). Scale bars in the merged images, 10 µm. **(B)** Diamonds show the percentage of DCX-positive cells labeled for IL17RA (left) and the percentage of IL17RA-positive cells labeled for DCX (right). Both percentages were calculated from one 61.51 × 61.51 µm CA1 field per fetus. The fractions show the number of double-positive cells divided by the total number of DCX-positive cells (left) or IL17RA-positive cells (right). **(C)** Small circles show background-corrected somatic IL17RA fluorescence in individual DCX-positive cells (10 cells per fetus). Diamonds show fetal means. Fluorescence is expressed in arbitrary units (a.u.). Panels B and C show the same three fetuses per litter (F1–F3, Supplementary Table S3). Black lines and error bars show the unweighted mean ± SEM of the three fetal values, also given below each group label. With one dam per group, the two litters were compared descriptively without statistical testing.

Somatic IL17RA fluorescence was quantified in ten DCX-positive cells per fetus (Fig. 1C). Individual values overlapped between litters. Fetal means ranged from 9.52 to 10.64 arbitrary units in the PBS litter and from 18.99 to 20.49 in the poly(I:C) litter. The corresponding background-corrected litter means were 10.14 ± 0.33 and 19.50 ± 0.49 (mean ± SEM, Supplementary Table S3B). In this descriptive comparison, mean somatic fluorescence was 1.92 times as high in the poly(I:C) litter as in the PBS litter.

### IL17RA labeling extends to neurite tips and growth cones by DIV2

The distribution of IL17RA was examined at 2 days *in vitro* (DIV2) in neurons cultured from hippocampi of E16.5 ICR mouse embryos. IL17RA immunoreactivity was observed along neurite shafts labeled for microtubule-associated protein 2 (MAP2) (Fig. 2A). At neurite tips, IL17RA labeling was also detected in F-actin-rich growth cones (Fig. 2B). Thus, IL17RA was detectable from the soma to the growth cone by DIV2.

**Figure 2.**
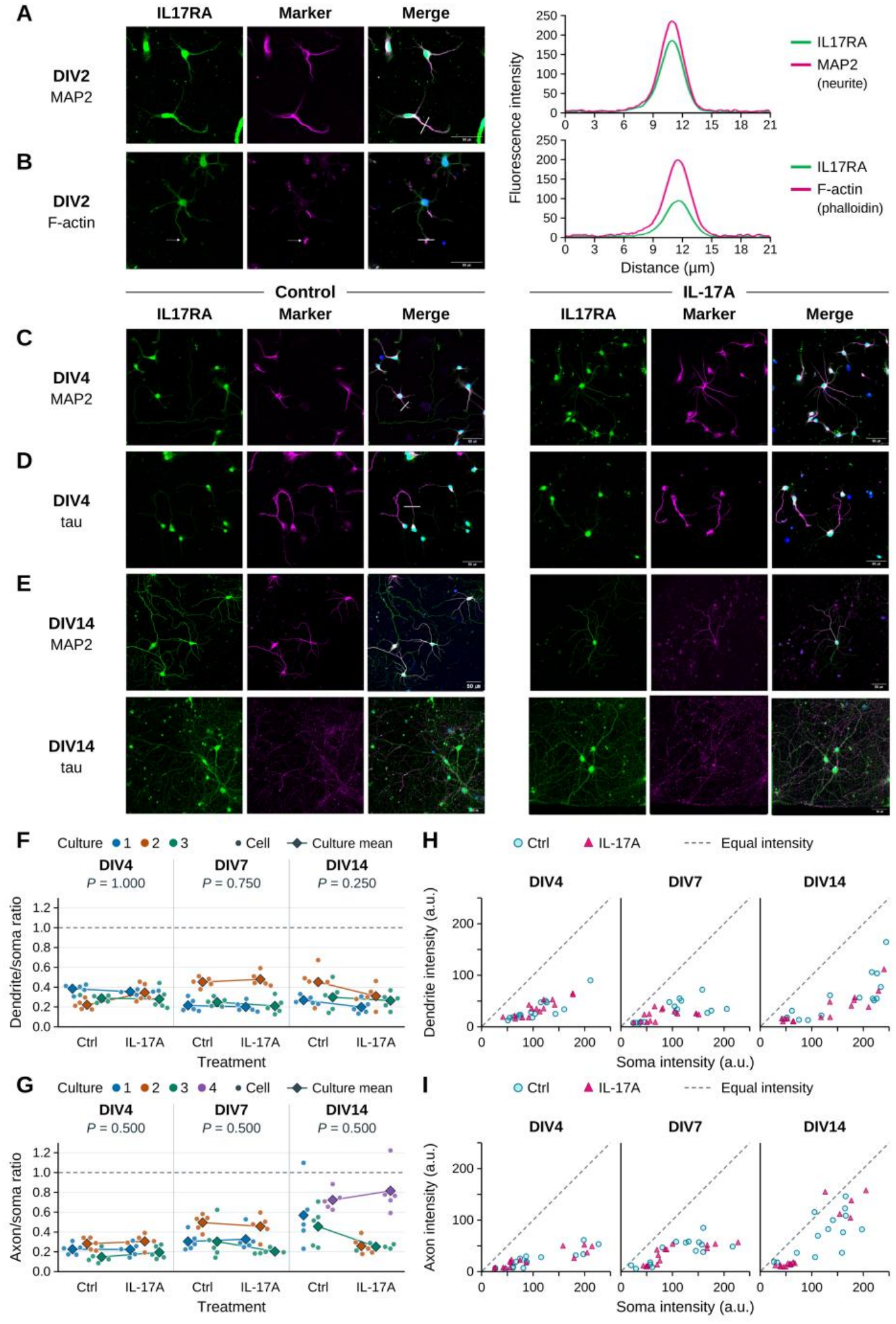
IL17RA localization in developing hippocampal neurons. **(A, B)** Representative DIV2 images show IL17RA in MAP2-positive neurites **(A)** and F-actin-rich growth cones **(B)**. Arrows in B mark the growth cone. White lines indicate the regions examined. The exact endpoints of the 0–21 µm profiles on the images could not be verified. **(C–E)** Control and IL-17A-treated neurons were labeled for IL17RA and either MAP2 or tau at DIV4 **(C, D)** and DIV14 **(E)**. White lines in the control images in C and D indicate the locations of additional line scans (profiles not shown). Scale bars in A–E, 50 µm. See Supplementary Figs. S2 (dendrites), S3 (tau overlap) and S4 (axons). **(F, G)** Dendrite-to-soma **(F)** and axon-to-soma **(G)** ratios of background-corrected IL17RA fluorescence. Dots represent neurons and diamonds represent culture means (five neurons each). Each group includes 15 neurons from three cultures per stage. Colors identify cultures within each stage. The dashed line marks a ratio of 1. Lines connect means from the same culture. Three pairs were available per stage except in **G** at DIV14, with two pairs and one unmatched culture per group. *P* values compare treatments within each stage by two-sided exact permutation tests of culture means without adjustment for multiple comparisons. **(H, I)** Background-corrected dendritic **(H)** or axonal **(I)** intensity versus somatic intensity in the same neurons as in **F** and **G**, respectively. Circles denote controls and triangles denote IL-17A-treated neurons. The dashed diagonal marks equal intensities.

Dendritic and axonal IL17RA labeling was examined in controls and in neurons exposed to IL-17A (10 ng/mL) for 24 h. At DIV4, labeling was observed along MAP2-positive dendrites and tau-positive axons (Fig. 2C,D). At DIV14, labeling extended throughout the dendritic arbor and along axons. IL17RA was also detected in fine processes with weak or undetectable MAP2 fluorescence (Fig. 2E). At both stages, IL17RA was detected in dendrites and axons in each treatment group.

Background staining and the effect of detergent permeabilization were assessed in DIV5 cultures. Cell-associated fluorescence in the IL17RA channel was markedly reduced when rabbit IgG was substituted for the anti-IL17RA antibody (Supplementary Fig. S1A,B). When both primary antibodies were omitted, little fluorescence was detected in the IL17RA channel and a weak residual signal was observed in the MAP2 channel. DAPI-stained nuclei remained visible (Supplementary Fig. S1C). IL17RA labeling of somata and processes was retained when Triton X-100 was omitted (Supplementary Fig. S1D). In the DIV5 series, both antibody controls showed little signal in the IL17RA channel, whereas labeling was retained without detergent.

### IL17RA fluorescence in dendrites and axons

Dendritic IL17RA fluorescence was compared with somatic fluorescence in 90 neurons (Fig. 2F,H). Somatic intensity exceeded dendritic intensity in every neuron. At DIV4, DIV7 and DIV14, mean dendrite-to-soma ratios were 0.298, 0.306 and 0.340 in controls and 0.326, 0.297 and 0.257 with IL-17A, respectively. At DIV14, the mean ratio was lower with IL-17A in each of the three matched preparations. The highest mean ratio was observed at DIV14 in controls and at DIV4 in treated neurons.

Axonal IL17RA fluorescence was assessed relative to somatic fluorescence in 90 neurons (Fig. 2G,I). Somatic intensity exceeded axonal intensity in 88 neurons. At DIV4, DIV7 and DIV14, mean axon-to-soma ratios were 0.219, 0.368 and 0.583 in controls and 0.241, 0.329 and 0.442 with IL-17A, respectively. In both groups, the mean axon-to-soma ratio was highest at DIV14.

Treatment groups and adjacent stages were compared using culture means (Fig. 2F,G). For the treatment comparisons at DIV4, DIV7 and DIV14, two-sided *P* values were 1.000, 0.750 and 0.250 for dendrites and 0.500 at each stage for axons. For DIV4 versus DIV7 and DIV7 versus DIV14, respectively, *P* values for dendrites were 1.000 and 0.667 in controls and 0.800 and 0.667 with IL-17A. The corresponding values for axons were 0.100 and 0.333 in controls and 0.300 and 0.833 with IL-17A. No statistically significant differences were detected between treatments or adjacent stages for either ratio.

IL17RA fluorescence was quantified along MAP2-positive dendrites at DIV4, DIV7 and DIV14 (Supplementary Fig. S2). In all 144 paths spanning at least 100 µm, mean IL17RA fluorescence exceeded the local background at 80–100 µm from the soma-facing endpoint. Mean fluorescence across paths was lower at 80–100 µm than at 0–20 µm in 73 of 84 reconstructions for IL17RA and 80 of 84 for MAP2. Across the 84 reconstructions, the median ratio of distal to proximal IL17RA intensity was 0.67 (interquartile range, 0.55–0.85). IL17RA labeling thus remained detectable distally, although its intensity was generally lower than near the soma.

Spatial overlap between IL17RA and tau immunofluorescence was assessed across 160 confocal image stacks at DIV4, DIV7 and DIV14 (Supplementary Fig. S3). In every stack, the correlation decreased when the tau channel was shifted by five pixels in any of four directions. The median decrease across stacks was 0.124 after averaging the four differences within each stack. The median Pearson correlation coefficient for the full stacks was 0.448 (interquartile range, 0.329–0.500) and fell to 0.385 when voxels with zero intensity in both channels were excluded. Of the IL17RA fluorescence above threshold, a median of 32.9% coincided with tau fluorescence above threshold. The median fraction of tau fluorescence overlapping IL17RA was 25.7%. Thus, the two signals overlapped partially across the imaged fields.

IL17RA and tau fluorescence were measured along ten putative axons at DIV4 (Supplementary Fig. S4A,B). At 70–90 µm from the trace origin, mean IL17RA intensity on the path exceeded the average of the two flanking bands in all ten images (median within-image difference, 73.8 arbitrary units, Supplementary Fig. S4C). Mean IL17RA intensity exceeded the value for the first 20 µm in four of ten traces at 70–90 µm and in six of ten at 100–120 µm (Supplementary Fig. S4D). Thus, IL17RA labeling was detected along the traced processes, but the direction of change with distance varied among them.

### Larger somata and more extensive arbors at all four stages

Soma area was compared between groups at each stage in 15 neurons per group from three independent culture preparations (Fig. 3A,B). At DIV2, DIV4, DIV7 and DIV14, mean soma areas were 153.0, 165.0, 213.8 and 174.0 µm² in controls and 230.3, 317.6, 282.4 and 309.1 µm² in IL-17A-treated neurons, respectively. In pooled cell-level comparisons, soma areas were greater in treated neurons at all four stages (nominal *P* = 0.0329 at DIV7 and *P* < 0.001 at the other three stages, Supplementary Table S2A(i)). The largest absolute difference in mean soma area was observed at DIV4.

**Figure 3.**
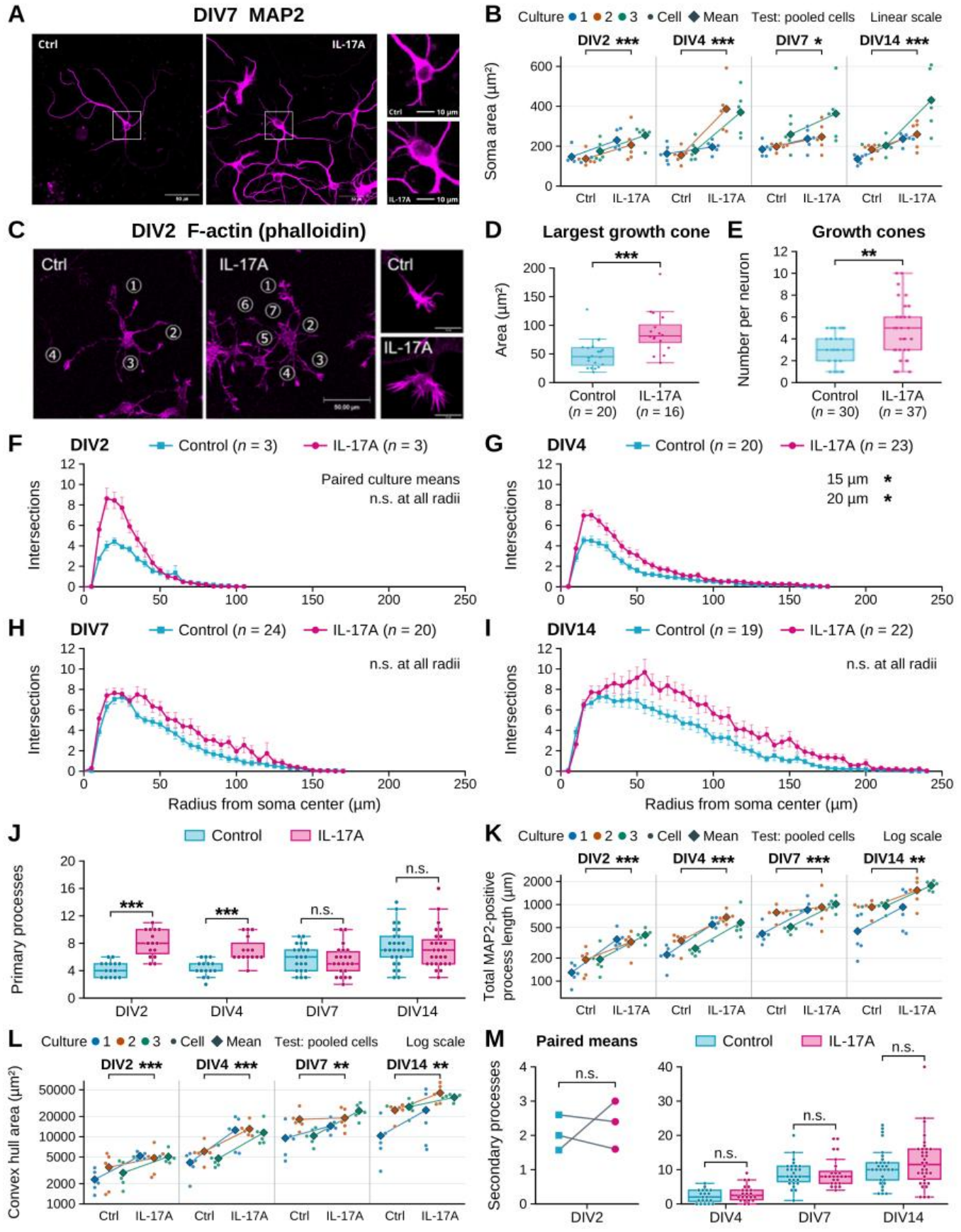
Neuronal morphology after 24 h of IL-17A exposure. **(A)** MAP2 staining at DIV7. White boxes mark the regions enlarged at right, with the control neuron above and the IL-17A-treated neuron below. Each inset spans approximately 40 × 40 µm. **(B)** Soma area. **(C)** DIV2 F-actin staining. Circled numbers identify primary neurites. **(D)** Largest growth cone area per neuron (control/treated, 20/16). **(E)** Growth cones per neuron (30/37). Sampling in **E** was expanded after an initial nonsignificant test. **(F–I)** Sholl intersections at 5-µm intervals (mean ± SEM), with zeros outside each sampled range. **F** shows means across three paired preparations at DIV2 (21/24 neurons). **G–I** show pooled neurons at DIV4, DIV7 and DIV14 (20/23, 24/20 and 19/22). Only **I** required a maximum sampled radius ≥100 µm (*post hoc*). **(J)** Primary processes (15/15, 15/15, 21/22 and 27/27 neurons at DIV2–14). **(K)** Total MAP2-positive process length. At DIV7, mean total dendritic length was 572.0 µm in controls and 930.3 µm with IL-17A. **(L)** Convex hull area. **(M)** Secondary processes. Lines connect paired DIV2 culture means (24/24). DIV4–14 counts (20/22, 27/24 and 30/34) use a separate scale. Analyses in **D**, **E** and **M** were *post hoc*. In **B**, **K** and **L**, circles represent 15 neurons per group at each stage. Colors identify preparations within stages. Lines connect paired means (diamonds, five neurons per group per preparation). Asterisks indicate pooled comparisons. The vertical axes in **K** and **L** are logarithmic. Supplementary Table S2A(i) reports the cell-level comparisons and paired culture means. In **D–J** and **M**, cyan denotes controls and magenta IL-17A. Box plots show neurons, medians and interquartile ranges (IQRs). Whiskers extend to observations within 1.5 IQRs of each box. Scale bars in A and C represent 50 µm in the main images and 10 µm in the insets. Two-sided tests compared neurons (Mann–Whitney *U*, exact in **B**, **K** and **L**) or paired culture means (exact permutation at DIV2 in **F** and **M**). Bonferroni correction covered radii per stage (**F–I**). Holm correction covered four pooled tests in **M** (Supplementary Table S2A(ii)). Other *P* values are nominal. \**P* < 0.05, \*\**P* < 0.01, \*\*\**P* < 0.001. n.s., *P* ≥ 0.05.

Total MAP2-positive process length and convex hull area were assessed in the same neurons (Fig. 3K,L). In pooled neurons, both measures were greater with IL-17A at DIV2 and DIV4 (all nominal *P* < 0.001) and at DIV7 (*P* = 0.000834 and 0.0075, respectively). At DIV7, mean total dendritic length was 572.0 µm in controls and 930.3 µm with IL-17A. At DIV14, the corresponding means were 777.8 and 1,411.1 µm, and the medians were 933.4 and 1,522.0 µm (pooled neurons, *U* = 41, nominal *P* = 0.0023). Mean convex hull area was 72% greater with IL-17A (36,160 vs. 21,012 µm², pooled neurons, *U* = 43, nominal *P* = 0.0032). At each stage, mean soma area, total process length and convex hull area were higher with IL-17A in all three preparations (paired permutation *P* = 0.250 for each comparison). Thus, the greater total process length in treated neurons was accompanied by a larger arbor at every stage examined.

### Primary and secondary process counts during neuronal development

Primary processes extending directly from the soma were counted at each developmental stage (Fig. 3J). At DIV2, the median number of primary neurites was 4 in controls and 8 in IL-17A-treated neurons (*P* = 0.000022). At DIV4, the corresponding medians were 4 and 6 primary dendrites (*P* = 0.000091). At DIV7, the medians were 6 and 5 (*P* = 0.40), and at DIV14 the median was 7 in both groups (*P* = 0.57). Higher primary process counts in treated neurons were therefore detected at DIV2 and DIV4.

Secondary processes arising directly from primary processes were counted in an exploratory analysis of 205 neurons (Fig. 3M and Supplementary Table S2A(ii)). At DIV2, the mean number of secondary processes per neuron was 2.06 ± 0.30 in controls and 2.33 ± 0.41 after IL-17A exposure (mean ± SEM across three paired culture preparations, exact *P* = 1.000). At DIV4, DIV7 and DIV14, the respective median counts were 2, 8 and 10 in controls and 2.5, 8 and 11.5 in treated neurons (Holm-adjusted *P* = 0.754, 0.909 and 0.909, respectively). No statistically significant difference in secondary process counts was detected at any stage.

### Growth-cone area and number at DIV2

At DIV2, the projected area of the largest growth cone on each neuron was measured in a *post hoc* analysis. Variation in growth-cone size was evident among F-actin-labeled tips on the same neuron (Fig. 3C). The mean maximum area was 49.5 ± 5.6 µm² in controls (20 neurons) and 87.5 ± 9.3 µm² in treated neurons (16 neurons, mean ± SEM, *U* = 51, *P* = 0.00055, Fig. 3D and Supplementary Table S2C). The mean maximum growth-cone area was approximately 77% greater in the IL-17A group.

Growth cones were counted in a separate *post hoc* analysis. No significant difference was detected in the initial sample of 20 control and 17 treated neurons (*U* = 146.5, *P* = 0.48). In the expanded sample, the median count was 3 in controls (30 neurons) and 5 in treated neurons (37 neurons). The respective means were 3.13 ± 0.25 and 4.89 ± 0.39 (mean ± SEM, *U* = 301.5, nominal *P* = 0.0013, Fig. 3E and Supplementary Table S2A(ii)). Because the initial result prompted expansion of the sample, the higher count in treated neurons is an exploratory finding.

### Proximal Sholl intersections at DIV2 and DIV4

The radial distribution of neurites at DIV2 was assessed by comparing Sholl profiles within three independent culture preparations (21 control and 24 IL-17A-treated neurons, Fig. 3F). At each radius from 15 to 30 µm, mean intersection counts were higher with IL-17A in all three preparations. The largest mean paired difference was observed at 15 µm (+4.63 intersections, 3.99 ± 0.45 in controls and 8.62 ± 1.01 with IL-17A, mean ± SEM, exact *P* = 0.250). No significant difference was detected at any of the 21 radii (Bonferroni-adjusted *P* = 1.000 for all, Supplementary Table S2B).

The influence of unsampled radii was assessed by restricting the DIV2 analysis to measured counts. At 10 µm, omission of two unsampled control neurons reduced the mean paired difference from +2.83 to +2.64 intersections (adjusted *P* = 1.000 in both analyses). All 45 neurons were sampled at every radius from 15 to 35 µm, so the differences in this interval were unaffected by the handling of unsampled radii.

At DIV4, Sholl profiles were compared in pooled neurons (20 control and 23 treated, Fig. 3G). All 43 neurons were sampled at 15 and 20 µm, where more intersections were observed in treated neurons (adjusted *P* = 0.033 and 0.031, respectively). At 25 and 30 µm, the adjusted *P* values were 0.225 and 1.000 (Supplementary Table S2B). Significant differences in the DIV4 analysis were confined to 15 and 20 µm from the soma center.

At DIV7 and DIV14, Sholl intersections were compared across 34 and 48 radii, respectively. At DIV7, the smallest adjusted *P* value was 0.247 at 95 µm (Fig. 3H). At this radius, the adjusted *P* value was 1.000 when only measured counts were included (13 of 24 control and 18 of 20 treated neurons). At DIV14, 19 control and 22 treated neurons with a maximum sampled radius of at least 100 µm were included (Fig. 3I). The minimum adjusted *P* value was 0.616 at 135 µm. When two previously measured IL-17A profiles were reinstated, the minimum adjusted *P* value was 1.000 (Supplementary Table S2B). After Bonferroni correction, no significant difference was detected at any individual radius at either stage.

Because the two analyses included different numbers of neurons, Sholl profiles and primary process counts were compared at the group level. At DIV2, the higher primary process count in pooled neurons was accompanied by more proximal intersections in each preparation. Only at DIV4 were significant differences detected in both measures in the pooled comparisons.

## Discussion

Brief exposure to IL-17A was associated with differences in both the number and spatial extent of neuronal processes. IL17RA was detected in immature CA1 neurons in fetal tissue and at neurite tips in culture (Fig. 1 and Fig. 2A,B). In pooled neurons, primary process counts were higher with IL-17A at DIV2 and DIV4 (Fig. 3J). At all four stages, treated neurons had larger somata and more extensive arbors. At DIV7 and DIV14, these differences were observed despite similar primary dendrite counts (Fig. 3B,J–L). Thus, the morphological differences associated with IL-17A exposure extended from the origins of primary neurites at the soma to the outer limits of the dendritic field.

### IL17RA labeling in immature CA1 neurons

IL17RA has previously been detected in adult CA1 neurons [12]. At E18, IL17RA was already detectable in most DCX-positive cells in CA1 (Fig. 1A,B). Conversely, DCX-positive cells accounted for most of the IL17RA-positive population in every field examined. These findings identify immature neurons as a major population of potential IL-17A targets in CA1 before birth.

The frequency and intensity of IL17RA labeling provide distinct information about immature neurons. Most DCX-positive cells met the criterion for IL17RA positivity in both litters (Fig. 1B). Within DCX-positive somata, mean IL17RA fluorescence was 1.92 times as high in the poly(I:C) litter as in the PBS litter (Fig. 1C). Labeling frequency reflects the proportion of cells above the detection threshold, whereas fluorescence intensity captures variation in signal within the somatic region defined by DCX. Because each maternal treatment was represented by a single litter, the effects of treatment and litter on mean somatic fluorescence could not be separated.

Several pathways may link maternal immune activation to fetal brain development. In mice, maternal IL-17A contributes to cortical abnormalities [3, 4], and fetal brain *Il17ra* transcript levels can increase after maternal immune challenge [3, 15]. Maternal gut bacteria influence the Th17 response [16]. After poly(I:C) challenge, reduced placental E-cadherin labeling and greater fetal loss were observed in dams overexpressing RORγt [17]. Intraventricular IL-17A also altered microglial distribution in the fetal cortex [6]. Local IL-17A concentrations and microglial responses were not measured in CA1. The placenta and fetal microglia [18] are potential mediators of maternal immune effects on the developing hippocampus.

Hippocampal subfields can differ in their responses to immune signaling. In adult mice overexpressing RORγt, lower Iba1 fluorescence and microglial density were detected in the dentate gyrus, with no corresponding difference in CA1 [8]. Here, CA1 was sampled in E18 C57BL/6J fetuses, whereas cultures were prepared from E16.5 ICR hippocampi without selection of a subfield. Only the tissue findings can therefore be assigned specifically to CA1.

### Subcellular distribution of IL17RA and potential sites of action

IL17RA labeling extended into distal dendritic segments at all three stages examined (Supplementary Fig. S2). Both IL17RA and MAP2 fluorescence were generally weaker distally. As dendrites taper, less labeled material may fall within a sampling window of fixed width. The observed intensity profiles therefore document the extent of dendritic labeling without establishing a gradient in receptor density.

IL17RA fluorescence was lower in dendrites and in most axons than in the corresponding somata (Fig. 2F–I). The mean axon-to-soma ratio was highest at DIV14 in both groups. The mean dendrite-to-soma ratio was highest at DIV14 in controls and at DIV4 in treated neurons. Objective magnification and the delineation of somatic regions can affect comparisons across stages. Saturation of somatic fluorescence, particularly in the DIV14 dendritic analysis, can inflate these ratios by reducing the measured somatic intensity. These ratios summarize the distribution of IL17RA immunoreactivity within individual neurons.

IL17RA labeling extended along individual tau-positive processes at DIV4. In whole image stacks, the correlation between the two signals decreased when the tau channel was displaced (Supplementary Fig. S3). Because somata and processes both contributed to this correlation, it could not be attributed to axons alone. When individual processes were traced, IL17RA fluorescence at 70–90 µm was consistently stronger on the path than in the flanking bands (Supplementary Fig. S4). The direction of the intensity change varied among traces, and differences in process caliber could influence the measured signal. These findings support the presence of IL17RA along putative axons without establishing a molecular interaction with tau.

Receptor trafficking can alter the relationship between intracellular fluorescence and surface availability. Dendritic transport of NMDA receptors involves MAP1A [19] and activity-dependent regulation of KIF17 [20]. Reduced KIF3B function lowered dendritic GluN2A and GluN2B through impaired transport and accelerated degradation, respectively [21]. In neurons depleted of KIF16B, more clusters of the AMPA receptor subunit GluA1 colocalized with early endosomes, and surface labeling of GluA1 decreased [22]. The dendritic and axonal profiles show where IL17RA immunoreactivity was detectable. Quantifying the fraction of IL17RA at the plasma membrane would require a surface-specific assay.

The growth cone is an actin-rich site of IL17RA labeling. In the representative DIV2 neuron, IL17RA immunoreactivity was detected in the F-actin-rich region of the growth cone (Fig. 2B). In another actin-rich compartment, the dendritic spine, enrichment of myosin Id was reduced by deletion of its tail homology 1 domain [23]. The spatial overlap at the neurite tip raises the question of whether actin helps retain IL17RA in the growth cone.

Both somata and growth cones are potential sites of IL-17A action. Background labeling was low in DIV5 controls (Supplementary Fig. S1). For the anti-IL17RA antibody used here (ab180904), the supplier lists western blotting and immunohistochemistry on paraffin sections as validated applications. The staining controls did not include IL17RA-deficient tissue or cells. Surface IL17RA and its association with IL17RC [11] were not assessed. In adult sympathetic neurons, IL-17A applied selectively to distal axons promoted outgrowth [13]. Direct exposure of the cultures allowed neuronal morphology to be assessed independently of maternal immune activation. Whether the response requires neuronal IL17RA or involves other cells in the culture remains open.

### Arbor extent and primary process number

The DIV2 Sholl profiles localized the largest mean difference to the region near the soma. At 15 µm, the mean numbers of intersections in the IL-17A group exceeded the corresponding control means by 3.35, 4.75 and 5.80 (Fig. 3F). In all three preparations, mean intersection counts were higher in the IL-17A group at each radius from 15 to 30 µm.

The number of processes emerging from the soma may help explain the proximal Sholl profiles at DIV2 and DIV4 (Fig. 3F,G,J,M). A single primary process can cross several concentric circles before it branches, so Sholl intersections reflect both the number of primary processes and their branching patterns [24]. At DIV2, mean secondary process counts were higher with IL-17A in one preparation and lower in the other two. At DIV4, the median secondary process counts were 2 in controls and 2.5 in treated neurons. The higher proximal intersection counts could therefore arise in part from the greater number of primary processes.

At DIV7 and DIV14, the spatial extent of the dendritic arbor provided information beyond that captured by process counts (Fig. 3J–M). Mean total dendritic length was 63% greater at DIV7 and 81% greater at DIV14 in the treated group. Mean convex hull area was 52% and 72% greater, respectively. At neither stage was a significant difference detected in primary or secondary process counts. Longer dendritic segments, more extensive higher-order branching or both could account for the larger dendritic fields.

Total dendritic length and convex hull area describe complementary features of the arbor. The convex hull encloses the traced dendrites and the space between them. A few long dendrites can expand this boundary, whereas branches within it can add length without expanding the field. In MAP2-deficient mice, dendritic shortening was observed in hippocampal cultures and was selective for apical dendrites in intact CA1 [25]. Resolving which dendrites account for the larger fields observed here would require tracing individual branches over time.

The association between IL-17A exposure and neurite outgrowth appears to vary across experimental systems. IL-17A promotes outgrowth in adult sympathetic and sensory neurons [13, 26] and influences human neural progenitor differentiation [27]. In primary mouse hippocampal neurons, Liu et al. reported fewer Sholl intersections beyond 50 µm and reduced total dendritic length after exposure to IL-17 (10 ng/mL) [14]. Their legend for Figure 2 specifies a 9-day exposure and a dimethyl sulfoxide control. In the present study, cultures received IL-17A at the same nominal concentration for 24 h or control medium without added IL-17A. The largest mean difference in Sholl counts at DIV2 occurred at 15 µm, and significant differences at DIV4 were confined to 15 and 20 µm. At DIV14, total dendritic length was greater in treated neurons. Differences in exposure duration, control conditions, developmental stage and tracing criteria limit direct comparison of the two studies.

### Growth-cone size and neurite advance

The expected maximum growth-cone area depends in part on the number of growth cones per neuron. At DIV2, the mean maximum area was approximately 77% greater in the IL-17A group (Fig. 3C,D). In a separate *post hoc* analysis, the median count in the expanded sample was three growth cones in controls and five in treated neurons (Fig. 3E). Even with identical size distributions, a larger sample of growth cones is more likely to include an unusually large one. Measuring all growth cones and accounting for their number per neuron would clarify whether the size distribution itself differed between groups.

Growth-cone size and neurite length can change in opposite directions. Forward movement depends on coordination between actin and microtubules [28–31]. In hippocampal neurons lacking tau and MAP1B, the largest axonal growth cone per neuron was enlarged despite reduced axonal elongation [32]. Axons were not distinguished from other neurites at DIV2 in the present study. Tracking individual tips over time would distinguish sustained extension from transient spreading or pausing.

### Implications for synaptic development

The spatial overlap of axons and dendrites constrains potential synaptic connectivity [33]. A wider dendritic field could bring more axons within reach. In marmoset prefrontal cortex, dendritic field area and spine number peaked at similar ages, yet subsequent spine loss varied by region [34]. Testing whether broader arbors increase opportunities for synaptic contact requires measuring axodendritic overlap and synapse density.

The effects of IL-17A may depend on age and circuit. Neutralizing IL-17A after MIA preserved hippocampal PSD-95 and GluN2B levels in juvenile offspring [5]. Neither protein differed detectably in adult mice overexpressing RORγt [8]. Synaptic strength and homeostatic responses shape circuit activity [35–37]. IL-17A can reduce cortical hyperactivity [7], increase amygdala excitability [38] and impair hippocampal potentiation [12]. Arbor size alone cannot predict these functional outcomes.

### IL-17A exposure and neuronal morphogenesis

IL17RA was detected in most DCX-positive immature neurons in fetal hippocampal CA1. In cultured hippocampal neurons, IL17RA labeling extended to growth cones at DIV2 and along dendrites and axons at later stages. At DIV2, the median number of primary neurites was twice as high in IL-17A-treated neurons as in controls, and the mean area of the largest growth cone per neuron was 77% greater. These observations identify growth cones as potential sites of IL-17A action during early neurite development.

After 24 h of IL-17A exposure, mean soma area, total process length and convex hull area were greater in treated neurons than in controls. This pattern was observed in all three independent culture preparations at each of the four developmental stages examined. At DIV14, the median number of primary dendrites was seven in both groups, yet mean total dendritic length was 81% greater and mean convex hull area was 72% larger in the IL-17A group. Thus, brief exposure to IL-17A was associated with more primary processes early in development and a broader dendritic field at later stages. This greater dendritic reach could increase opportunities for synaptic contact with axons during circuit formation.

## Methods

Given the variability in responses to maternal poly(I:C) across cohorts [39], we compared the two litters descriptively. Measurements from neurons in the same culture may be correlated, so treating them as independent can overstate precision [40].

### Animals and ethical approval

We used C57BL/6J and ICR mice (*Mus musculus*) in separate experiments. For the tissue study, we obtained pregnant C57BL/6J mice aged 6–10 weeks from CLEA Japan, Inc. (Tokyo, Japan). For all cultures, we used ICR mice from a stock originally obtained from CLEA Japan. The sex of individual E16.5 embryos and E18 fetuses was not determined. Mice were maintained under standard specific-pathogen-free conditions at 20–26 °C on a 12-h light/12-h dark cycle (lights on at 07:00 and off at 19:00), with food and water available *ad libitum*.

The University of Tsukuba approved the animal protocols for Figs. 1–3 after review by its Animal Experiment Committee (approval nos. 23-190, 24-151, 25-172, and 26-167). All procedures followed the university’s guidelines for the care and use of laboratory animals. The manuscript was prepared with reference to the ARRIVE 2.0 reporting recommendations [41].

### Maternal immune activation

Maternal immune activation (MIA) was induced at embryonic day 12.5 (E12.5) by a single intraperitoneal administration of polyinosinic–polycytidylic acid sodium salt [poly(I:C); P1530-25MG, Sigma-Aldrich] at 20 mg/kg body weight. Poly(I:C) was stored at −20 °C and thawed at room temperature before use. A 2 mg/mL working solution was prepared in phosphate-buffered saline (PBS) and administered at 10 mL/kg body weight. The control dam received the same volume of PBS (10 mL/kg) by intraperitoneal injection. We calculated injection volumes from maternal body weight before dosing.

Dams were assigned to PBS or poly(I:C) without randomization. We collected fetal brains at E18 for IL17RA and doublecortin (DCX) immunohistochemistry. All available archived CA1 samples from one litter per group were analyzed. The same three E18 fetuses per litter were used for cell counts and somatic fluorescence measurements (Fig. 1B,C).

### E18 fetal brain collection and fixation

At E18, both C57BL/6J dams were euthanized by cervical dislocation without anesthesia. Maternal death was confirmed before removal of the uterus and collection of the fetuses. The fetuses were immersed in 100% ethanol for several seconds for surface decontamination. A cervical incision was then made to euthanize each fetus and facilitate penetration of the fixative. Cessation of spontaneous movement was confirmed in each fetus. No additional euthanasia procedure was performed before fixation.

The fetuses were subsequently immersion-fixed in 4% paraformaldehyde (PFA) prepared in 0.1 M phosphate buffer (PB) for 48 h at 4 °C. After fixation, the brains were dissected and transferred to 30% sucrose in 0.1 M PB for cryoprotection. Brains were maintained in the sucrose solution until they had completely sunk, after which they were frozen on dry ice and stored at −80 °C until sectioning.

Coronal sections were cut at a thickness of 40 µm using a sliding microtome (REM-710; Yamato Kohki, Japan). The free-floating sections were stored at −30 °C in cryoprotectant solution containing 30% glycerol, 30% ethylene glycol, and 40% 0.1 M PB until immunohistochemical staining.

### Primary culture of hippocampal neurons and IL-17A treatment

Culture chambers were precoated with 0.04% polyethyleneimine (PEI; Sigma-Aldrich) for 2 h at room temperature and washed twice with distilled water. The chambers were subsequently coated overnight with 1 mg/mL poly-L-lysine (P2636, Sigma-Aldrich) and washed twice with distilled water before use.

At embryonic day 16.5 (E16.5), ICR dams were euthanized by cervical dislocation. After removal from the uterus, the embryos were decapitated without anesthesia. Hippocampi from littermates were pooled for each culture preparation. Dissected hippocampi were maintained in Ca^2+^/Mg^2+^-free HBSS (084-08345, Wako, Japan), incubated in 0.25% trypsin in HBSS for 15 min at 37 °C, and then washed twice with HBSS. The tissue was mechanically dissociated by gentle trituration, and the resulting cell suspension was used for cell counting. We plated dissociated cells at 2.6 × 10^4^ cells/cm² in both 8-well and 12-well chamber slides (80841 and 81201, respectively, ibidi, Germany).

Cells were initially plated in minimum essential medium (MEM; 11090-081, Gibco) supplemented with glucose, sodium pyruvate, GlutaMAX, and 10% horse serum (16050-122, Gibco). Approximately 3–4 h after plating, the medium was replaced with MEM supplemented with 6 g/L glucose (13057-35, Nacalai Tesque), 1 mM sodium pyruvate (199-03062, Wako), 2 mM GlutaMAX (35050-061, Gibco), and 2% NeuroBrew-21 (130-093-566, Miltenyi Biotec). We maintained cultures at 37 °C in 5% CO2 without further routine medium changes.

Within each preparation, wells were randomly assigned to control or IL-17A treatment. We replaced half the medium 24 h before fixation (250 µL of 500 µL in 8-well slides and 150 µL of 300 µL in 12-well slides). For treated wells, the replacement medium contained 20 ng/mL recombinant mouse IL-17A (421-ML-025, R&D Systems, Minneapolis, MN, USA), giving a final concentration of 10 ng/mL. Control wells received the same medium without added IL-17A.

We fixed different wells at DIV2, DIV4, DIV7 and DIV14. Developmental staging and interpretation of MAP2- and tau-positive compartments were guided by established descriptions of hippocampal neuronal polarization in culture [42, 43].

### Immunohistochemistry

We labeled IL17RA and DCX in free-floating coronal sections (40 µm) from E18 mice. Supplementary Table S1 lists the antibodies used for tissue sections and cultured neurons. Sections were washed three times for 5 min each in 1× PBS and blocked and permeabilized for 60 min at room temperature in PBS containing 1% bovine serum albumin (BSA), 0.3% Triton X-100, and 0.1% sodium azide.

Sections were incubated overnight at 4 °C in blocking solution with rabbit polyclonal anti-IL17RA (1:200, ab180904, Abcam) and guinea pig polyclonal anti-DCX (1:2000, AB2253, Merck Millipore). After three 5-min PBS washes, sections were incubated for 4–5 h at room temperature in the dark with goat anti-rabbit IgG Alexa Fluor 488 (1:1000; A-11070, Invitrogen) and goat anti-guinea pig IgG Alexa Fluor 568 (1:1000; A-11075, Invitrogen). Both antibody incubations used gentle agitation.

After secondary labeling, sections underwent three 5-min PBS washes and nuclei were counterstained with DAPI (0.5 µg/mL) for 10 min at room temperature. Sections were mounted on MAS-coated slides (SMAS-01/MAS-01, Matsunami Glass Ind., Ltd., Japan) and coverslipped with VECTASHIELD Vibrance Antifade Mounting Medium (H-1700, Vector Laboratories).

### Immunocytochemistry

For the main experiments, immunocytochemistry was performed at DIV2, DIV4, DIV7 and DIV14. Cells were fixed with 4% PFA (P6148, Sigma-Aldrich) in PBS for 15 min at room temperature. The cells were then permeabilized and blocked for 1 h at room temperature in PBS containing 3% BSA and 0.1% Triton X-100, followed by overnight incubation with primary antibodies at 4 °C. Separate samples were double-labeled for IL17RA and either MAP2 or tau. The following primary antibodies were used: rabbit polyclonal anti-IL17RA (1:200; ab180904, Abcam), mouse monoclonal anti-MAP2 (clone HM-2; 1:2000; M4403, Sigma-Aldrich), and mouse monoclonal anti-Tau-1 (clone PC1C6; 1:1000; MAB3420, Merck Millipore).

On the following day, cells were washed three times for 5 min each with PBS containing 0.05% Tween-20 and incubated for 1 h at room temperature with goat anti-rabbit IgG Alexa Fluor 488 (1:1000; A-11070, Invitrogen) and goat anti-mouse IgG Alexa Fluor 568 (1:1000; A-11019, Invitrogen). IL17RA immunoreactivity was visualized in the Alexa Fluor 488 channel, whereas MAP2 and tau immunoreactivities were visualized in the Alexa Fluor 568 channel.

For analysis of growth cones in DIV2 neurons, F-actin was labeled with Phalloidin-iFluor 594 Conjugate (1:1000; cat. 23122, AAT Bioquest) for 30 min at room temperature. Nuclei were counterstained with DAPI (1:2000 from a 1 mg/mL stock solution; 62248, Thermo Scientific) for 10 min at room temperature. Samples were mounted using VECTASHIELD Vibrance Antifade Mounting Medium (H-1700, Vector Laboratories).

### Immunocytochemical control conditions

Four wells on one slide were stained in parallel at DIV5 (Supplementary Fig. S1). Cells were blocked with 5% BSA. Standard staining included permeabilization with 0.1% Triton X-100 and labeling with anti-IL17RA and anti-MAP2. In the second well, polyclonal rabbit IgG (1:200, 30000-0-AP, Proteintech) replaced anti-IL17RA. Both primary antibodies were omitted in the third well and Triton X-100 in the fourth. All wells received secondary antibodies for 2 h and DAPI for 5 min. Acquisition settings differed from those used for the quantitative analyses. These controls were evaluated qualitatively within the DIV5 series.

### Image acquisition and processing

We acquired all images of hippocampal CA1 used in Fig. 1A–C with a Leica SP8 confocal laser scanning microscope (Leica Microsystems, Germany). For cell counts (Fig. 1B) and fluorescence measurements (Fig. 1C), we acquired *z*-stacks using identical settings across samples within each analysis. We analyzed individual optical sections for both tissue measurements.

For quantitative imaging of cultured neurons, confocal z-stacks were acquired on a Leica SP8 with 40×/1.30 or 63×/1.40 oil immersion objectives (HC PL APO CS2). Maximum-intensity projections were used for dendritic, axonal and somatic fluorescence measurements (Fig. 2F–I), neuronal morphometry (Fig. 3) and dendritic profiles (Supplementary Fig. S2). IL17RA and tau overlap was measured in the original optical sections (Supplementary Fig. S3). Axonal profiles were measured in exported color images with 8 bits per channel (Supplementary Fig. S4).

We used Fiji (ImageJ) for the image measurements in Figs. 1–3 [44]. For figure preparation, images were cropped and adjusted for brightness and contrast in Adobe Photoshop (Adobe Inc.) and Affinity Photo 2 (Serif). Display adjustments were applied uniformly across each image.

### IL17RA and DCX double labeling in hippocampal CA1 at E18

We examined a single 61.51 × 61.51 µm field in CA1 on the twelfth optical section of each *z*-stack. We scored one plane per fetus to avoid duplicate counts. Files were coded to conceal treatment. The 8-bit display ranges were fixed at 0–200 for DAPI, 0–90 for IL17RA and 0–60 for DCX. Pixel values were unchanged.

An observer used the Cell Counter plugin in Fiji (ImageJ 1.54p) to classify every cell whose DAPI-stained nucleus did not touch the image border. DCX labeling around more than half of the nucleus defined a DCX-positive cell. Somatic IL17RA labeling clearly above the local background defined an IL17RA-positive cell. For each fetus, the number of cells meeting both criteria was expressed as a percentage of all DCX-positive cells and, separately, as a percentage of all IL17RA-positive cells in the same field.

### IL17RA fluorescence in DCX-positive somata of hippocampal CA1

An observer blinded to maternal treatment selected ten cells in CA1 from one section per fetus using only the DCX and DAPI channels. Eligible cells lay 0.6–7.2 µm below the section surface. For each cell, the observer chose the optical plane in which the DCX-labeled soma appeared largest and manually outlined the soma. In Fiji, we applied a fixed 8-bit threshold of 50–255 to the DCX channel and measured mean IL17RA fluorescence in the DCX-positive pixels within this outline.

For each cell, the three recorded background measurements were averaged and subtracted from the somatic IL17RA signal. Background regions of interest (ROIs) were 3 × 3 µm and were located in cell-free areas of the same optical plane without DAPI or DCX labeling. The ten corrected values were averaged for each fetus and expressed in arbitrary units (a.u.).

### IL17RA fluorescence across neurites and growth cones at DIV2

At DIV2, IL17RA localization was assessed in images of MAP2-positive neurites and F-actin-rich growth cones (Fig. 2A,B). The fluorescence profiles are shown for illustration only. Axons and dendrites were not distinguished at this stage.

### Dendritic, axonal and somatic IL17RA fluorescence

IL17RA fluorescence was measured in MAP2-positive dendrites or tau-positive axons and in the somatic cytoplasm of the same neuron (Fig. 2F–I). Dendritic fluorescence was measured along MAP2-positive traces on maximum-intensity projections. For the axonal measurements, somata and strongly tau-positive segments were outlined manually with stage and treatment visible. The somatic boundary was placed where the process narrowed to 5 µm or less.

For each neuron, the mean intensity of four background ROIs was subtracted from both measurements. The corrected dendritic or axonal intensity was divided by the corrected somatic intensity (Fig. 2F,G). Paired intensities are shown in arbitrary units (Fig. 2H,I). For one DIV4 control neuron, the recorded somatic intensity was retained despite a discrepancy with the value obtained from the saved ROI. For four treated neurons at DIV4, dendritic and somatic measurements were obtained from an image with rescaled intensities. Neurons with saturated somatic pixels were retained. In the DIV14 dendritic analysis, at least 20% of somatic pixels reached the 8-bit maximum in 8 of 15 control and 7 of 15 treated neurons.

For each compartment, five neurons per treatment group were sampled from each of three preparations at each stage. Preparations were matched by culture date and available dam identifiers. For dendrites, all three preparations were matched between groups at each stage. For axons, three pairs were available at DIV4 and DIV7 and two at DIV14. Both unmatched DIV14 preparations were retained. Image selection for Supplementary Fig. S3 and Supplementary Fig. S4 is described below.

### IL17RA fluorescence along MAP2-positive dendrites

In a separate *post hoc* analysis (Supplementary Fig. S2), we sampled archived confocal images along dendritic paths traced in Fiji with SNT. The images were acquired with a 40×/1.30 oil immersion objective at DIV4 and DIV14 and a 63×/1.40 oil immersion objective at DIV7. DIV2 was excluded because axons and dendrites were not distinguished at that stage. Each reconstruction comprised the paths traced for one marked soma. Distance was measured along each projected path from the endpoint nearer the soma marker.

A custom script sampled the 8-bit maximum-intensity projections of the IL17RA and MAP2 channels in 1 µm segments. For each segment, fluorescence was estimated by bilinear interpolation at four equally spaced positions along the path and five transverse positions spanning ±0.4 µm. The median of 72 background samples taken 3–5 µm to either side of the path was subtracted from the mean of the 20 on-path measurements in each channel. Negative values were retained.

Paths were eligible if the proximal endpoint lay within 15 µm of the soma marker, the path was at least 20 µm long and MAP2 fluorescence exceeded the local background in at least 16 of the first 20 segments. Of 568 eligible paths in 120 reconstructions, 144 paths in 84 reconstructions spanned all five consecutive 20 µm intervals. Only these paths were used to compare distances. For each channel, interval means were averaged across paths within each reconstruction with equal weight and divided by the corresponding 0–20 µm mean.

### Spatial overlap of IL17RA and tau immunofluorescence

For a *post hoc* analysis of IL17RA and tau labeling (Supplementary Fig. S3), 188 archived confocal stacks from DIV4, DIV7 and DIV14 were screened. Seven duplicate copies and three stacks with incomplete tau acquisition were excluded. Two other pairs of identical stacks carried conflicting treatment or developmental stage labels at the time of screening. Both copies in each pair were excluded. For 14 pairs of probable repeat acquisitions, only the earlier complete stack was retained. Repeat acquisitions were identified by aligning projections at a common spatial scale. At least 80% of the smaller field had to overlap, with a correlation of at least 0.60 in each channel between the high-pass-filtered projections in the shared region.

A custom script calculated Pearson’s correlation coefficient across corresponding voxels in each of the 160 retained stacks using the original 8-bit intensities without background subtraction. All optical sections were included, with zero and saturated values retained. The calculation was repeated after excluding voxels with zero intensity in both channels. To assess spatial alignment, the tau channel was shifted by five pixels (0.60–1.89 µm) in each of four directions along the image axes. For each direction, correlations before and after displacement were computed over the same overlapping region without wrapping. The decrease in correlation was averaged across the four directions for each stack.

An intensity threshold was determined separately for each channel in each stack by Otsu’s method [45]. For each thresholded Manders coefficient [46], the intensity of one marker was summed over voxels exceeding both thresholds and divided by its total intensity in voxels exceeding its own threshold. The two coefficients quantify the fractions of IL17RA fluorescence overlapping tau (tM1) and tau fluorescence overlapping IL17RA (tM2).

### Fluorescence profiles along putative axons at DIV4

For a post hoc analysis (Supplementary Fig. S4), one putative axon was traced in each of ten archived DIV4 images. One additional image had been excluded because the soma of origin lay outside the field. IL17RA and tau intensities were remeasured from the green and red channels, respectively, using the spatial calibration of each image (2.640–5.012 pixels/µm). Trace origins were estimated by matching the initial intensity profiles to the images. For trace 7, an intermediate waypoint was specified near an adjacent process. Paths were traced by minimizing a cost that decreased with increasing tau intensity, then smoothed and refined using the local tau intensity centroid.

Both channels were sampled by bilinear interpolation every 0.1 µm along the first 120 µm of each path. Seven equally spaced samples across a 0.6-µm band perpendicular to the path were averaged without further background subtraction. Profiles were displayed as 2-µm means. At 70–90 µm, mean IL17RA intensity on the path was compared with the mean of two bands of equal width centered 2 µm on either side. For each trace, the 0–20 µm mean was subtracted from the means at 70–90 and 100– 120 µm.

### Neuron selection, soma area and process counts

At each stage, soma area, total process length and convex hull area were measured in the same 15 neurons per group (Fig. 3B,K,L). Each of three independent preparations contributed five neurons per group. Neurons were selected if overlap with neighboring somata or processes did not affect any of the three measurements. Sample sizes differed for other outcomes. Treatment identity was known during selection of imaging fields and neurons. Series numbers were used to mask treatment identity during data compilation and statistical testing.

At DIV2, DIV4, DIV7 and DIV14, we defined the somatic boundary on MAP2-labeled projections where each primary process narrowed to a diameter of 5 µm or less. We classified MAP2-positive processes extending directly from the soma as primary neurites at DIV2 and primary dendrites at DIV4, DIV7 and DIV14. Branches arising directly from a primary process were counted as secondary processes if they were at least 5 µm long.

The same observer traced soma contours to measure area and counted processes with knowledge of treatment and developmental stage. For primary process counts (Fig. 3J), the numbers of neurons (control/IL-17A) were 15/15 at DIV2, 15/15 at DIV4, 21/22 at DIV7 and 27/27 at DIV14. The DIV2 primary process dataset omitted one treated neuron with four neurites. The reason was not recorded in the data file. Secondary process counts (Fig. 3M) were available for 24/24, 20/22, 27/24 and 30/34 neurons at DIV2, DIV4, DIV7 and DIV14, respectively.

### Total process length and arbor area

An observer blinded to treatment traced all MAP2-positive neurites at DIV2 and dendrites at later stages. Total process length was obtained by summing the traced path lengths in SNT (Fiji). An observer aware of treatment measured convex hull area in SNT as the area of the smallest convex polygon enclosing the traced processes of each neuron.

### Growth-cone morphology

We identified growth cones at DIV2 by F-actin labeling at neurite tips and included filopodia and lamellipodia in their outlines. An observer aware of treatment outlined the largest growth cone per neuron in Fiji and measured its projected area (µm²) in 20 control and 16 IL-17A-treated neurons (Fig. 3D).

Growth cones were counted per neuron (Fig. 3E). After the initial comparison of 20 control and 17 treated neurons showed no statistically significant difference, additional images were acquired with a target of 30 neurons per group. The expanded analysis included all neurons scored across three imaging sessions (30 control and 37 treated).

### Sholl analysis

An observer blinded to treatment placed the Sholl origin at the center of each MAP2-positive soma. In Fiji [44], the observer used the Sholl Analysis plugin [47] to count intersections with MAP2-positive neurites at DIV2 and dendrites at later stages. We used the observed counts without curve fitting. We analyzed radii in 5-µm steps from 5 µm to 105, 175, 170 and 240 µm at DIV2, DIV4, DIV7 and DIV14, respectively.

Duplicate profiles were counted once in the DIV2 control and DIV14 IL-17A groups. For Fig. 3I, a maximum sampled radius of at least 100 µm was required in both groups (*post hoc* criterion). Two treated profiles that met this criterion in an earlier dataset were absent from the final dataset for undocumented reasons. A sensitivity analysis reinstated their original counts and retained the correction for 48 radii. The unfiltered comparison and changes in profile inclusion are reported in Supplementary Table S2B.

Zeros were assigned below each neuron’s first sampled radius and above its last. A sensitivity analysis retained measured counts, including zeros, and the original Bonferroni correction. At DIV2, this analysis required observations in both groups in all three preparations.

### Outcome measures and statistical analysis

#### Outcomes and sample size

The prespecified primary outcomes in fetal CA1 were the percentage of DCX-positive cells labeled for IL17RA and the mean somatic IL17RA fluorescence of DCX-positive cells (Fig. 1B,C). The percentage of IL17RA-positive cells labeled for DCX was calculated from the same counts as an additional descriptive measure. In culture, the primary outcomes were soma area, Sholl intersections, primary process count, total process length and convex hull area (Fig. 3B,F–L). For these analyses, DIV4 and DIV14 were added to the original DIV2 and DIV7 schedule. Inspection of the stained images prompted *post hoc* analyses of growth-cone area and number (Fig. 3D,E). Additional *post hoc* analyses examined secondary process counts (Fig. 3M), the dendrite-to-soma ratio (Fig. 2F) and fluorescence profiles and spatial overlap (Supplementary Figs. S2–S4).

The target of 15 neurons per group and stage for soma area, total process length and convex hull area was based on laboratory experience without a formal power calculation. In the SuperPlots (Fig. 2F,G and Fig. 3B,K,L), lines connect means from the same preparation within a stage.

#### Descriptive analysis of fetal CA1

The dam was the experimental unit for maternal treatment. Each treatment was represented by one litter, and the two litters were compared descriptively (Fig. 1B,C). Both labeling percentages and mean somatic fluorescence were calculated separately for each fetus. Litter means and SEMs were calculated from the three unrounded fetal values, with equal weight given to each fetus. For Fig. 1C, we divided the poly(I:C) litter mean by the PBS litter mean.

#### Dendrite-to-soma and axon-to-soma fluorescence ratios

Individual ratios were averaged within each preparation, treatment and stage (Fig. 2F,G). The three preparation means were weighted equally. Two-sided exact permutation tests compared treatments at each stage and adjacent stages within each treatment. The dendritic analysis was *post hoc*.

Treatment labels were retained or swapped independently within each pair and, for DIV14 axons, between the two unmatched preparations (eight assignments per comparison). DIV4 and DIV7 shared no preparations (20 allocations). DIV7 and DIV14 shared one preparation. Its stage labels were retained or swapped, and the four remaining means were allocated two per stage (12 allocations). The *P* value was the fraction of assignments with an absolute mean difference at least as large as observed. The seven comparisons per compartment were unadjusted.

#### Fluorescence profiles and spatial overlap with tau

For dendritic profiles (Supplementary Fig. S2), median normalized intensities were calculated across reconstructions at each distance. For IL17RA and tau overlap (Supplementary Fig. S3), medians were calculated across stacks, with the four directional changes in correlation averaged within each stack. For axonal profiles (Supplementary Fig. S4), on-path minus flanking intensity differences were summarized by their median across the ten traces. Acquisition settings varied and culture identifiers were incomplete. All three analyses were descriptive, with no tests of treatment or stage differences.

#### Neuronal morphology in culture

For Fig. 3B,K,L, measurements from 15 neurons per group were pooled at each stage and compared using two-sided exact Mann–Whitney *U* tests. The *U* statistic refers to controls. These exploratory comparisons were selected for reporting after inspection of the paired results and did not account for clustering within wells or preparations. In Fig. 3K,L, logarithmic scales were used only for display.

For sensitivity analyses of soma area, total process length and convex hull area, the means of five neurons per group were paired within each preparation using culture identifiers, dates and available dam records. At DIV2, Sholl intersections and secondary process counts (Fig. 3F,M) were averaged separately for each treatment within each preparation. Sholl means were calculated at each radius.

For paired analyses of morphology, the three preparations were weighted equally and treated as independent within each stage. Treatment labels were assumed to be exchangeable within each preparation under the null hypothesis. For Sholl counts, labels were swapped for the entire profile. The two-sided exact permutation *P* value was the fraction of eight label assignments with an absolute mean paired difference at least as large as observed. With three pairs, the smallest attainable two-sided *P* value was 0.250 (2 of 8 assignments).

For growth-cone measurements and primary and secondary process counts, neurons were pooled within each group at each stage examined (Fig. 3D,E,J,M). Sholl intersections were analyzed in the same way at DIV4, DIV7 and DIV14 (Fig. 3G–I). Two-sided Mann–Whitney *U* tests were performed using a normal approximation with continuity and tie corrections. These tests did not account for clustering within cultures.

#### Multiple comparisons and significance threshold

Bonferroni correction covered 21, 35, 34 and 48 Sholl radii at DIV2, DIV4, DIV7 and DIV14, respectively. For secondary process counts, Holm correction was applied to the four stage-specific comparisons of pooled neurons. The pooled DIV2 comparison was retained for this correction, but the paired culture analysis was used for inference at DIV2 (Supplementary Table S2A(ii)). The four comparisons were repeated in separate sensitivity analyses that omitted either one DIV4 control neuron absent from a second data file or two DIV7 records with conflicting treatment and image labels. Other tests were unadjusted for multiplicity. The nominal threshold was *P* < 0.05.

### Use of artificial intelligence

The authors used ChatGPT (OpenAI) to assist with editing the manuscript, writing and running code for image analysis, and checking numerical summaries. The authors take responsibility for the analyses and their interpretation.

## List of abbreviations

AdAMS: Advanced Animal Model Support
AMPA: α-amino-3-hydroxy-5-methyl-4-isoxazolepropionic acid
ARE: Advancing Researcher Experience
ARRIVE: Animal Research: Reporting of In Vivo Experiments
a.u.: arbitrary units
BSA: bovine serum albumin
CA1: Cornu Ammonis area 1
Ctrl: control
DAPI: 4′,6-diamidino-2-phenylindole
DCX: doublecortin
DIV: days *in vitro*
E: embryonic day
F-actin: filamentous actin
GluA1: AMPA receptor subunit 1
GluN2A: NMDA receptor subunit 2A
GluN2B: NMDA receptor subunit 2B
HBSS: Hanks’ balanced salt solution
Iba1: ionized calcium-binding adapter molecule 1
ICC: immunocytochemistry
IHC: immunohistochemistry
IL-17A: interleukin-17A
IL17RA: interleukin-17 receptor A
IL17RC: interleukin-17 receptor C
IQR: interquartile range
JSPS: Japan Society for the Promotion of Science
KAKENHI: Grants-in-Aid for Scientific Research
KIF3B: kinesin family member 3B
KIF16B: kinesin family member 16B
KIF17: kinesin family member 17
MAP1A: microtubule-associated protein 1A
MAP1B: microtubule-associated protein 1B
MAP2: microtubule-associated protein 2
MEM: minimum essential medium
MIA: maternal immune activation
NIBB: National Institute for Basic Biology
NMDA: *N*-methyl-D-aspartate
PB: phosphate buffer
PBS: phosphate-buffered saline
PEI: polyethyleneimine
PFA: paraformaldehyde
poly(I:C): polyinosinic–polycytidylic acid
PSD-95: postsynaptic density protein 95
Q1, Q3: first and third quartiles
ROI: region of interest
RORγt: retinoic acid receptor-related orphan receptor γt
SEM: standard error of the mean
SNT: neuronal tracing and analysis software for Fiji (formerly Simple Neurite Tracer)
Th17: T helper 17
tM1: thresholded Manders coefficient for IL17RA fluorescence overlapping tau
tM2: thresholded Manders coefficient for tau fluorescence overlapping IL17RA

## Declarations

### Ethics approval and consent to participate

The University of Tsukuba approved the animal protocols for Figs. 1–3 after review by its Animal Experiment Committee (approval nos. 23-190, 24-151, 25-172, and 26-167). All procedures followed the university’s guidelines for the care and use of laboratory animals. Consent to participate was not applicable because this study did not involve human participants, human data, or human tissue.

### Consent for publication

Not applicable.

### Availability of data and materials

Summary data are provided in the figures and supplementary tables. The analysis tables and available microscopy images may be requested from either corresponding author. The authors plan to deposit the available data in a public repository before final acceptance.

### Authors’ contributions

**KI** Methodology, Validation, Formal analysis, Investigation, Data curation, Writing – original draft, Visualization, and Writing – review & editing.

**KN** Methodology, Validation, Formal analysis, Investigation, Data curation, Visualization, and Writing – review & editing.

**SS** Validation, Investigation, Data curation, and Writing – review & editing.

**AK** Validation, Investigation, Data curation, and Writing – review & editing.

**SK** Validation, Investigation, Data curation, and Writing – review & editing.

**YK** Validation, Investigation, Data curation, and Writing – review & editing.

**MM** Resources and Writing – review & editing.

**SI** Resources and Writing – review & editing.

**YT** Conceptualization, Resources, Supervision, Project administration, and Writing – review & editing.

**TS** Conceptualization, Methodology, Validation, Formal analysis, Investigation, Resources, Data curation, Writing – original draft, Writing – review & editing, Visualization, Supervision, Project administration, and Funding acquisition.

## Acknowledgements

We thank Kyoko Kishi, Haruki Yabuoshi, and Sara Takaishi for helpful discussions and critical comments. We also thank the staff of the Institute of Medicine Core Facility and the Organization for Open Facility Initiatives at the University of Tsukuba for their support. This work was supported by the National Institute for Basic Biology (NIBB) Collaborative Research Program (19-509) to TS.

## Supplementary material

**Supplementary Tables S1–S3**. Antibodies and staining conditions (S1), neuronal morphology and sensitivity analyses (S2), and fetal and litter summaries of IL17RA and DCX labeling in hippocampal CA1 (S3).

**Supplementary Fig. S1**. Controls for IL17RA immunocytochemistry in DIV5 hippocampal neurons. The four staining conditions assess background labeling and the effect of detergent permeabilization.

**Supplementary Fig. S2**. IL17RA immunofluorescence along MAP2-positive dendrites. Local background and dendritic fluorescence at 80–100 µm (A) and normalized intensity profiles over the first 100 µm (B) are shown for control and IL-17A-treated cultures at DIV4, DIV7 and DIV14.

**Supplementary Fig. S3**. Spatial overlap of IL17RA and tau immunofluorescence in cultured hippocampal neurons. Correlations before and after displacement of the tau channel (A), whole-stack correlations (B) and thresholded Manders coefficients (C, D) are shown for 160 confocal image stacks.

**Supplementary Fig. S4**. IL17RA and tau fluorescence along putative axons at DIV4. The two fluorescence profiles (A, B), on-path and flanking IL17RA intensities (C) and changes relative to the first 20 µm (D) are shown for ten traces.

**Supplementary Fig. S1.**
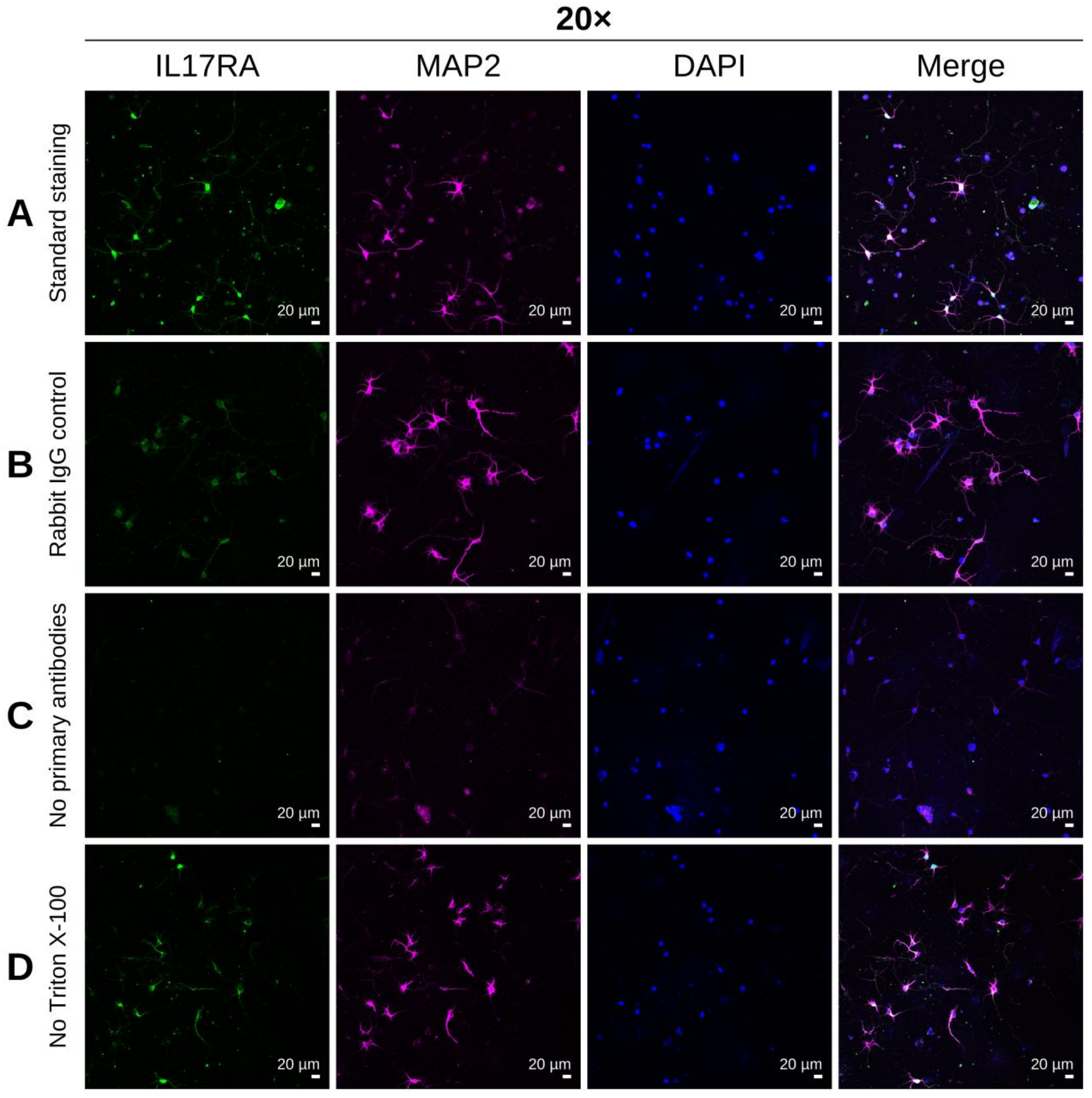
Controls for IL17RA immunocytochemistry in DIV5 hippocampal neurons. Each row shows a single field imaged with a 20× objective. From left to right, the columns show the IL17RA (green), MAP2 (magenta) and DAPI (blue) channels and the merged image. **(A)** Standard staining with anti-IL17RA and anti-MAP2 antibodies. **(B)** Polyclonal rabbit IgG replaced the anti-IL17RA antibody. **(C)** Both primary antibodies were omitted. **(D)** Triton X-100 was omitted from the permeabilization and blocking solution. All four wells received both secondary antibodies and DAPI. Scale bars, 20 µm.

**Supplementary Fig. S2.**
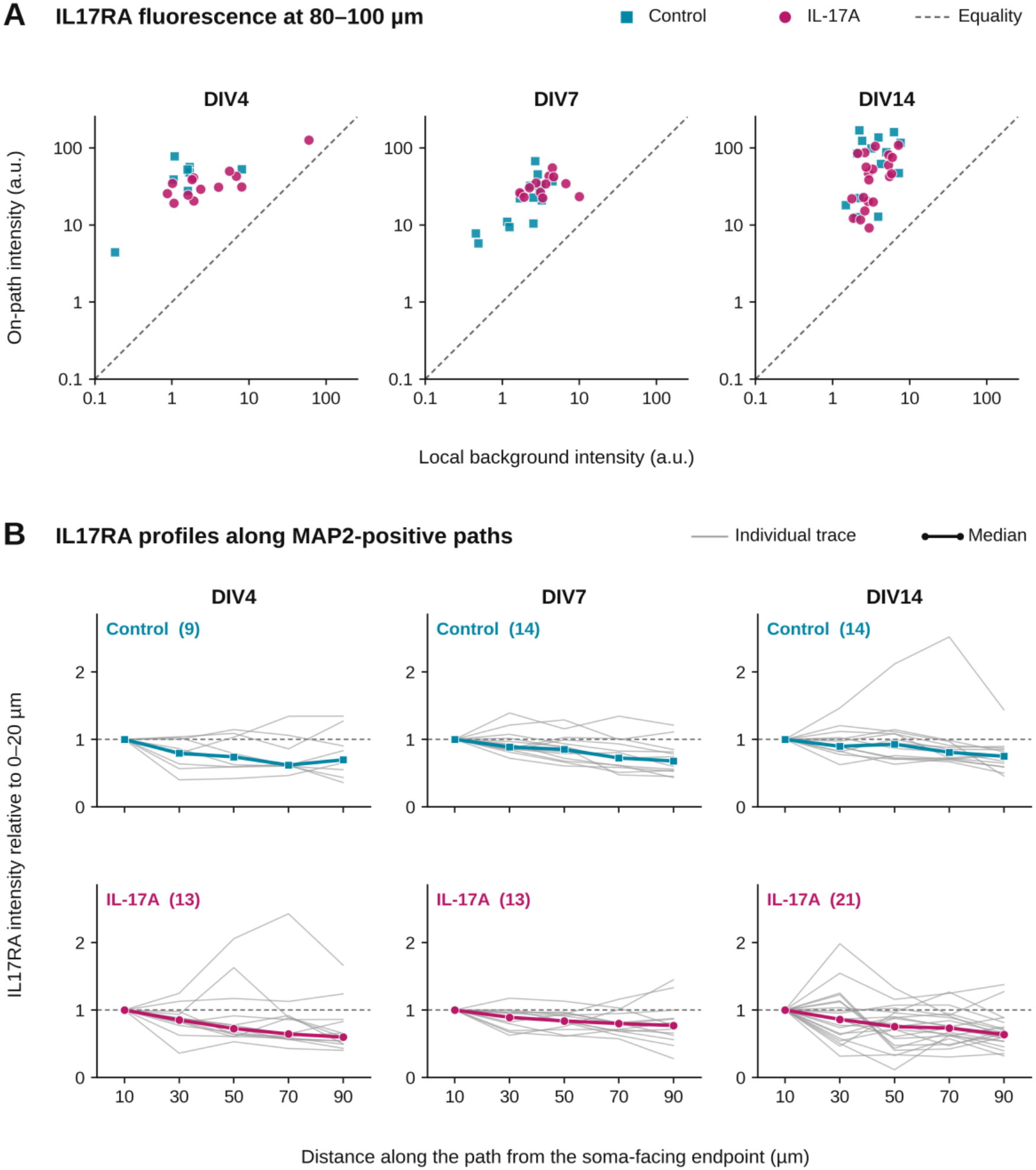
IL17RA immunofluorescence along MAP2-positive dendrites. **(A)** Mean IL17RA fluorescence at 80–100 µm is plotted against the corresponding local background on logarithmic axes. Each point represents one reconstruction, with values averaged across paths spanning at least 100 µm. Cyan squares indicate controls and magenta circles indicate IL-17A treatment. The dashed diagonal indicates equal intensities. a.u., arbitrary units. **(B)** Background-corrected IL17RA intensity was averaged across the same paths in each reconstruction and normalized to the 0–20 µm mean. Points mark the midpoints of 20 µm intervals measured along the path from its soma-facing endpoint. Gray lines show individual reconstructions, colored lines show medians and the dashed line marks the proximal reference. Both panels summarize 144 paths in 84 reconstructions from 83 fields. Numbers in parentheses indicate reconstructions, which could share a culture of origin. Acquisition settings varied across fields. The profiles describe the distribution of fluorescence within dendrites. DIV, days *in vitro*.

**Supplementary Fig. S3.**
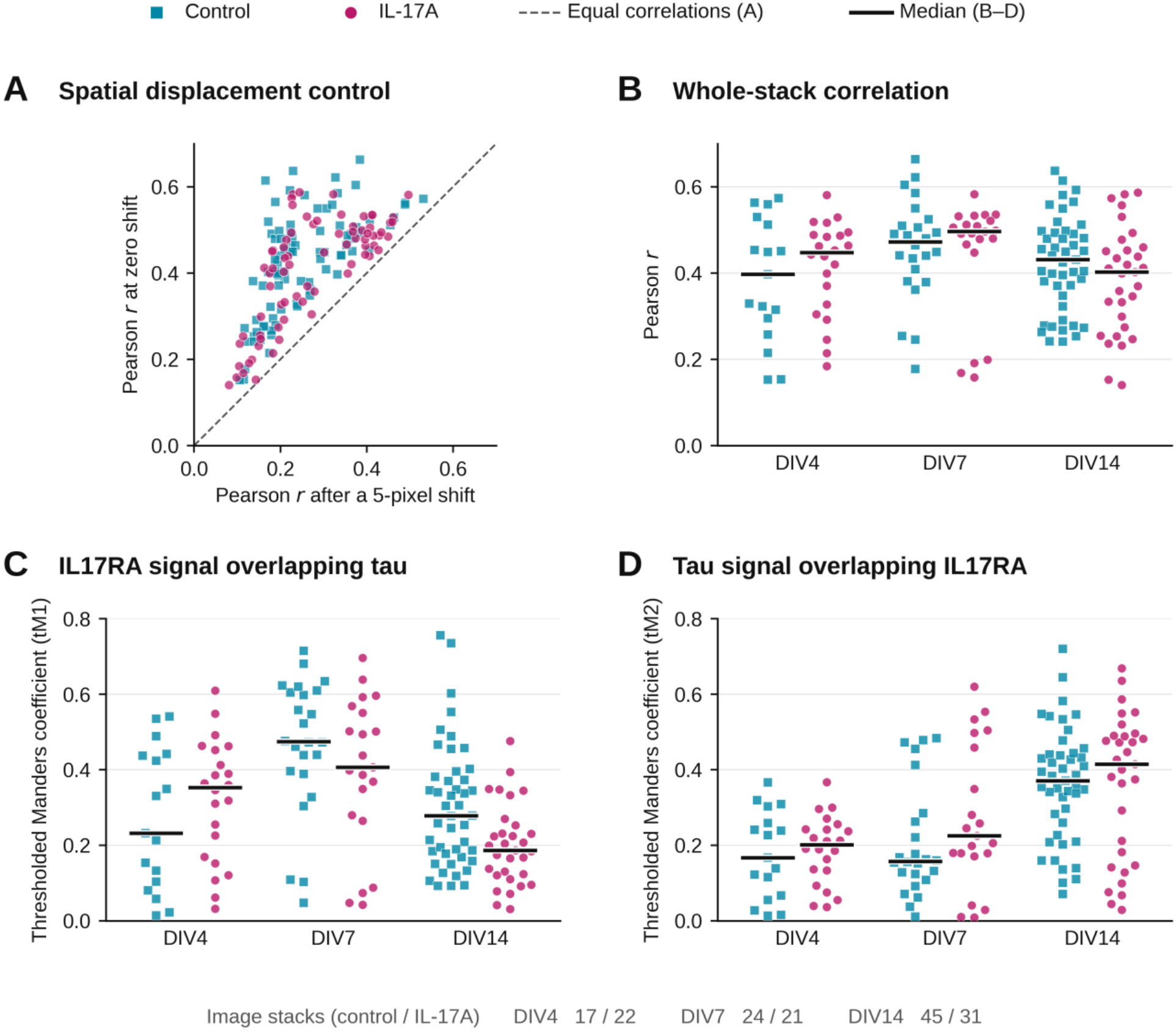
Spatial overlap of IL17RA and tau immunofluorescence. **(A)** Pearson correlations between IL17RA and tau intensities before displacement (vertical axis) and after shifting the tau channel by five pixels in each of four directions (horizontal axis). Each coordinate is the mean of four correlations calculated over the corresponding regions of overlap. The dashed line indicates equal correlations. **(B)** Pearson correlation coefficients for the full, unshifted stacks. **(C, D)** Thresholded Manders coefficients show the fraction of IL17RA fluorescence overlapping tau (tM1, **C**) and the fraction of tau fluorescence overlapping IL17RA (tM2, **D**). Only intensities above the respective channel thresholds contributed to these fractions. Each point represents one confocal stack of cultured hippocampal neurons. The analysis covered the entire field, including somata and processes. Cyan squares indicate controls and magenta circles indicate IL-17A treatment. The numbers of stacks in control and treated cultures were 17 and 22 at DIV4, 24 and 21 at DIV7, and 45 and 31 at DIV14, respectively. Horizontal bars in **B–D** indicate group medians. Stacks could originate from the same culture. DIV, days *in vitro*.

**Supplementary Fig. S4.**
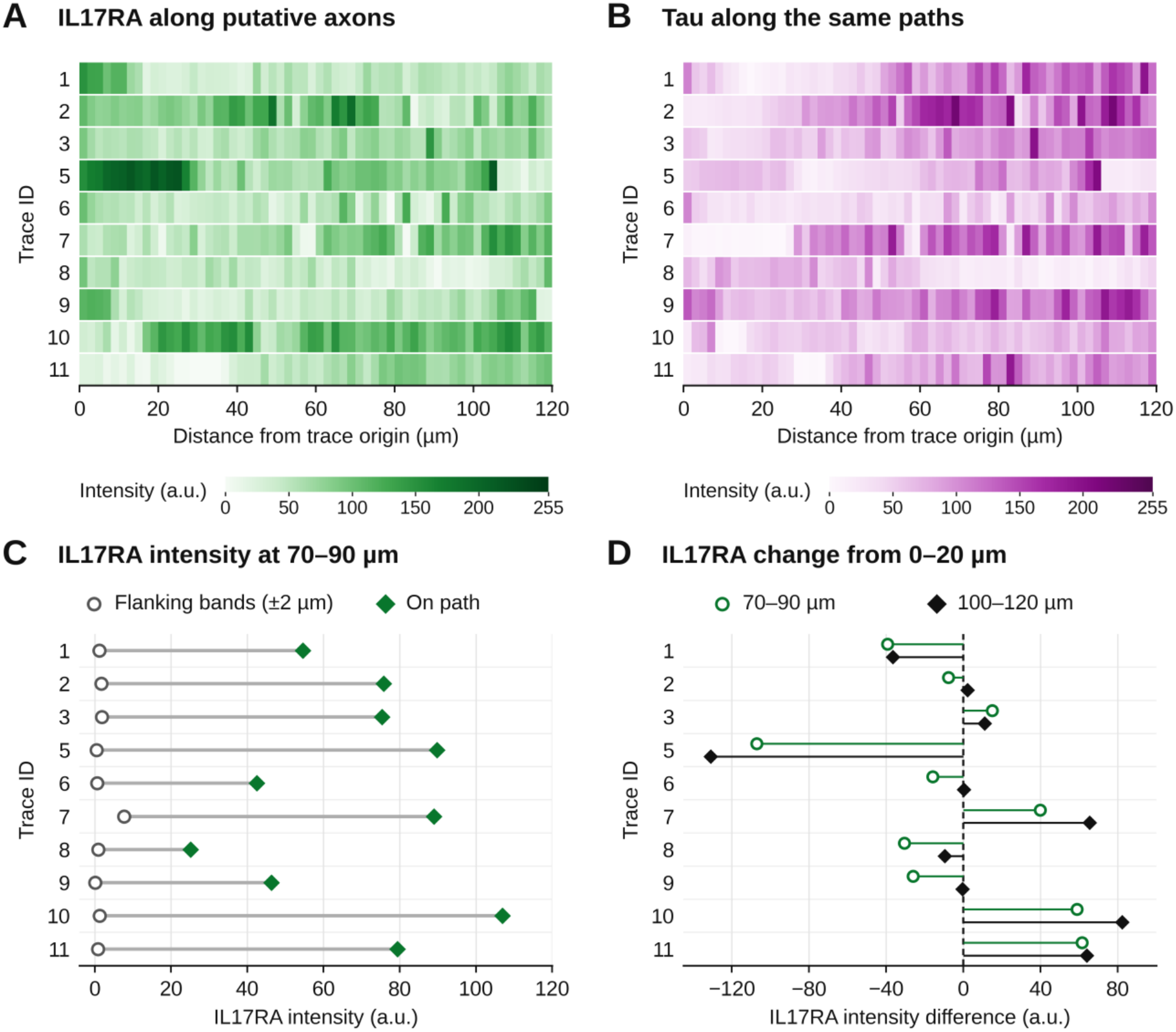
IL17RA and tau fluorescence along putative axons at DIV4. **(A, B)** Heatmaps show mean IL17RA (green, **A**) and tau (magenta, **B**) fluorescence in consecutive 2-µm intervals along ten putative axons in cultured hippocampal neurons. One path per image was traced using the tau signal. Distance was measured from the estimated start of each trace. **(C)** At 70–90 µm, mean IL17RA intensity on each path (green diamond) is paired with the mean of two flanking bands centered 2 µm on either side (open circle). Lines connect measurements from the same image. **(D)** For each trace, mean IL17RA intensity over the first 20 µm was subtracted from the mean at 70–90 µm (open circle) and 100–120 µm (filled diamond). The vertical dashed line marks zero difference. Each row represents the same trace across all panels. Trace identifiers (1–3 and 5–11) follow the source records. Intensities were measured in exported color images using a 0.6-µm-wide sampling band. Branches and weak signals introduced uncertainty in some paths, particularly beyond 90 µm. The ten traces represent individual images and may share a culture of origin. DIV, days *in vitro*. a.u., arbitrary units.

## Supplementary Tables S1–S3

**Supplementary Table S1.** Antibodies and staining conditions. Immunohistochemistry (IHC) was performed on hippocampal sections from C57BL/6J fetuses at embryonic day 18 (E18). Hippocampal neurons from E16.5 ICR embryos were examined by immunocytochemistry (ICC) at 2, 4, 7 and 14 days *in vitro* (DIV). Staining controls were examined at DIV5.

| **Antibody or stain** | **Host and type** | **Supplier and catalog number** | **Dilution or concentration** | **Application** |
|---|---|---|---|---|
| anti-IL17RA | Rabbit<br>Polyclonal | Abcam<br>ab180904 | 1:200 | IHC and ICC |
| anti-DCX | Guinea pig<br>Polyclonal | Merck Millipore<br>AB2253 | 1:2000 | IHC |
| anti-MAP2 | Mouse monoclonal<br>Clone HM-2 | Sigma-Aldrich<br>M4403 | 1:2000 | ICC |
| anti-Tau-1 | Mouse monoclonal<br>Clone PC1C6 | Merck Millipore<br>MAB3420 | 1:1000 | ICC |
| Rabbit IgG | Rabbit<br>Polyclonal | Proteintech<br>30000-0-AP | 1:200 | IgG control<br>Fig. S1B |
| anti-rabbit IgG<br>Alexa Fluor 488 | Goat<br>Secondary | Invitrogen<br>A-11070 | 1:1000 | IHC and ICC<br>IL17RA |
| anti-guinea pig IgG<br>Alexa Fluor 568 | Goat<br>Secondary | Invitrogen<br>A-11075 | 1:1000 | IHC<br>DCX |
| anti-mouse IgG<br>Alexa Fluor 568 | Goat<br>Secondary | Invitrogen<br>A-11019 | 1:1000 | ICC<br>MAP2 or tau |
| Phalloidin-iFluor 594 | F-actin probe | AAT Bioquest<br>23122 | 1:1000 | ICC at DIV2<br>Growth cones |
| DAPI | Nuclear stain | Thermo Scientific<br>62248 | 0.5 µg/mL | IHC and ICC |
| **Staining conditions** |  |  |  |  |
| **Step** | **E18 coronal sections (40 µm)** |  | **Cultured neurons (DIV2, 4, 7, 14)** |  |
| Blocking and permeabilization | 1% BSA, 0.3% Triton X-100 and 0.1% sodium azide in PBS for 1 h at RT |  | 3% BSA and 0.1% Triton X-100 in PBS for 1 h at RT |  |
| Primary antibodies | Overnight at 4 °C |  | Overnight at 4 °C |  |
| Secondary antibodies | 4–5 h at RT in the dark |  | 1 h at RT |  |
| Phalloidin | Not used |  | 30 min at RT (DIV2 only) |  |
| DAPI | 10 min at RT |  | 10 min at RT |  |

**DIV5 controls (Supplementary Fig. S1).** Four wells on one slide received 5% BSA for blocking, both secondary antibodies for 2 h and DAPI for 5 min. (A) Standard staining with anti-IL17RA and anti-MAP2. (B) Polyclonal rabbit IgG replaced anti-IL17RA. (C) Both primary antibodies were omitted. (D) Triton X-100 was omitted.
BSA, bovine serum albumin. PBS, phosphate-buffered saline. RT, room temperature. The DAPI catalog number refers to ICC, for which a 1 mg/mL stock was diluted 1:2000.

**Supplementary Table S2A(i).** Neuronal morphology by stage. At each stage, the same 15 cell records per group were used for all three outcomes. Each of three culture preparations contributed five records per group. **Main analysis of pooled cells (**Fig. 3B**,K****,L)** Two-sided exact Mann–Whitney *U* tests compared groups at each stage. *U* is reported for controls. The 12 nominal *P* values are unadjusted and do not account for dependence among cells from the same preparation.

| **Outcome** | **DIV** | **Control median (Q1–Q3)** | **IL-17A median (Q1–Q3)** | ***U*** | **Nominal *P*** |
|---|---|---|---|---|---|
| **3B Soma area (µm<sup>2</sup>)** | 2 | 135.3 (124.2–172.7) | 234.3 (177.7–280.7) | 33 | 0.000578 |
| 3B Soma area (µm<sup>2</sup>) | 4 | 158.1 (133.6–198.7) | 274.7 (223.9–401.5) | 22 | 0.0000562 |
| 3B Soma area (µm<sup>2</sup>) | 7 | 204.4 (174.5–234.7) | 249.3 (218.6–322.4) | 61 | 0.0329 |
| 3B Soma area (µm<sup>2</sup>) | 14 | 176.0 (146.0–204.2) | 262.5 (237.7–327.1) | 25 | 0.000113 |
| **3K Total length (µm)** | 2 | 160.0 (116.6–205.0) | 368.7 (294.3–417.6) | 12 | 0.00000351 |
| 3K Total length (µm) | 4 | 254.4 (214.0–355.8) | 571.3 (481.2–673.6) | 8 | 0.000000864 |
| 3K Total length (µm) | 7 | 492.2 (402.4–757.9) | 884.8 (699.4–1,059.6) | 35 | 0.000834 |
| 3K Total length (µm) | 14 | 933.4 (662.1–980.7) | 1,522.0 (972.6–1,910.2) | 41 | 0.0023 |
| **3L Hull area (µm<sup>2</sup>)** | 2 | 2,408 (1,647–4,078) | 5,018 (4,359–5,588) | 32 | 0.000478 |
| 3L Hull area (µm<sup>2</sup>) | 4 | 4,821 (3,694–5,736) | 11,866 (8,742–15,847) | 10 | 0.00000179 |
| 3L Hull area (µm<sup>2</sup>) | 7 | 11,703 (8,890–15,830) | 16,527 (14,004–24,386) | 49 | 0.0075 |
| 3L Hull area (µm<sup>2</sup>) | 14 | 24,525 (12,765–28,209) | 40,146 (30,941–43,000) | 43 | 0.0032 |
| **Sensitivity analysis of paired culture means** |  |  |  |  |  |
| **Outcome** | **DIV** | **Control mean ± SEM** | **IL-17A mean ± SEM** | **Mean Δ** | **Paired *P*** |
| **Soma area (µm<sup>2</sup>)** | 2 | 153.0 ± 11.3 | 230.3 ± 13.9 | +77.3 | 0.250 |
| Soma area (µm<sup>2</sup>) | 4 | 165.0 ± 6.9 | 317.6 ± 61.0 | +152.6 | 0.250 |
| Soma area (µm<sup>2</sup>) | 7 | 213.8 ± 22.9 | 282.4 ± 40.4 | +68.6 | 0.250 |
| Soma area (µm<sup>2</sup>) | 14 | 174.0 ± 20.0 | 309.1 ± 61.3 | +135.1 | 0.250 |
| **Total length (µm)** | 2 | 170.9 ± 20.7 | 358.6 ± 22.0 | +187.7 | 0.250 |
| Total length (µm) | 4 | 275.4 ± 33.7 | 604.3 ± 40.7 | +329.0 | 0.250 |
| Total length (µm) | 7 | 572.0 ± 111.0 | 930.3 ± 47.8 | +358.3 | 0.250 |
| Total length (µm) | 14 | 777.8 ± 164.7 | 1,411.1 ± 251.7 | +633.4 | 0.250 |
| **Hull area (µm<sup>2</sup>)** | 2 | 2,910 ± 348 | 5,018 ± 106 | +2,108 | 0.250 |
| Hull area (µm<sup>2</sup>) | 4 | 4,979 ± 565 | 12,387 ± 461 | +7,408 | 0.250 |
| Hull area (µm<sup>2</sup>) | 7 | 12,682 ± 2,766 | 19,297 ± 2,847 | +6,615 | 0.250 |
| Hull area (µm<sup>2</sup>) | 14 | 21,012 ± 5,403 | 36,160 ± 5,923 | +15,148 | 0.250 |
| **Individual culture means (control / IL-17A)** |  |  |  |  |  |
| **Panel** | **DIV** | **Culture 1** | **Culture 2** | **Culture 3** | **Positive pairs** |
| **3B** | 2 | 147.2 / 230.3 | 137.0 / 206.2 | 175.0 / 254.5 | 3 / 3 |
| 3B | 4 | 162.8 / 196.0 | 154.3 / 386.6 | 178.0 / 370.2 | 3 / 3 |
| 3B | 7 | 184.6 / 237.2 | 197.9 / 247.1 | 258.9 / 363.0 | 3 / 3 |
| 3B | 14 | 135.6 / 236.7 | 183.3 / 259.7 | 203.1 / 430.9 | 3 / 3 |
| **3K** | 2 | 129.4 / 350.8 | 190.5 / 325.0 | 192.7 / 399.9 | 3 / 3 |
| 3K | 4 | 221.3 / 549.2 | 337.3 / 683.8 | 267.5 / 579.9 | 3 / 3 |
| 3K | 7 | 416.1 / 850.1 | 786.8 / 925.1 | 513.0 / 1,015.6 | 3 / 3 |
| 3K | 14 | 448.8 / 927.0 | 926.3 / 1,533.5 | 958.2 / 1,772.9 | 3 / 3 |
| **3L** | 2 | 2,310 / 5,181 | 3,514 / 4,819 | 2,906 / 5,055 | 3 / 3 |
| 3L | 4 | 4,133 / 12,555 | 6,052 / 13,089 | 4,753 / 11,517 | 3 / 3 |
| 3L | 7 | 9,543 / 14,487 | 18,197 / 19,065 | 10,307 / 24,340 | 3 / 3 |
| 3L | 14 | 10,352 / 24,894 | 24,813 / 44,964 | 27,871 / 38,621 | 3 / 3 |

Length includes MAP2-positive neurites at DIV2 and dendrites thereafter. Q1 and Q3 denote the lower and upper quartiles.
Means ± SEM are based on three equally weighted culture means. Mean Δ is the average within-pair difference (IL-17A minus control) before rounding. Two-sided exact permutation tests used all eight within-pair label assignments (minimum *P* = 0.250).
Cultures 1–3 are ordered by preparation date within each stage (blue, orange and green in Fig. 3B,K,L). A positive pair has a higher mean with IL-17A. All analyses used the original measurement scale.

**Supplementary Table S2A(ii).** Process and growth-cone counts. Control neurons were compared with neurons exposed to IL-17A (10 ng/mL) for 24 h. The DIV2 comparison of secondary processes used paired preparation means. Other comparisons on this page used pooled neurons. All tests were exploratory and two-sided.

| **Secondary processes per neuron at DIV2 by culture preparation (Fig. 3M)** |  |  |  |  |  |  |  |
| **Preparation** | **Neurons<br>Ctrl / IL-17A** | **Control<br>mean** | **IL-17A<br>mean** | **Paired<br>difference** | **Exact *P*** |  |  |
|---|---|---|---|---|---|---|---|
| Culture 1 | 14 / 14 | 1.57 | 3.00 | +1.43 | — |  |  |
| Culture 2 | 5 / 5 | 2.00 | 1.60 | −0.40 | — |  |  |
| Culture 3 | 5 / 5 | 2.60 | 2.40 | −0.20 | — |  |  |
| **All three** | 24 / 24 | 2.06 ± 0.30 | 2.33 ± 0.41 | +0.28 | 1.000 |  |  |
| **Primary and secondary processes per neuron in pooled samples** |  |  |  |  |  |  |  |
| **Process (figure)** | **DIV** | ***n*<br>Ctrl / IL-17A** | **Median<br>control** | **Median<br>IL-17A** | ***U*** | **Raw *P*** | **Holm *P*** |
| Primary (3J) | 2 | 15 / 15 | 4 | 8 | 11 | 0.000022 | — |
| Primary (3J) | 4 | 15 / 15 | 4 | 6 | 20 | 0.000091 | — |
| Primary (3J) | 7 | 21 / 22 | 6 | 5 | 266 | 0.40 | — |
| Primary (3J) | 14 | 27 / 27 | 7 | 7 | 397.5 | 0.57 | — |
| Secondary (3M) | 4 | 20 / 22 | 2 | 2.5 | 174.5 | 0.2514 | 0.754 |
| Secondary (3M) | 7 | 27 / 24 | 8 | 8 | 337 | 0.8124 | 0.909 |
| Secondary (3M) | 14 | 30 / 34 | 10 | 11.5 | 454 | 0.4543 | 0.909 |
| **Growth cones per neuron at DIV2 (Fig. 3E)** |  |  |  |  |  |  |  |
| **Sample** | ***n*<br>Ctrl / IL-17A** | **Median<br>Ctrl / IL-17A** | **Control<br>mean ± SEM** | **IL-17A<br>mean ± SEM** | ***U*** | **Raw *P*** |  |
| Initial | 20 / 17 | — | — | — | 146.5 | 0.48 |  |
| Expanded | 30 / 37 | 3 / 5 | 3.13 ± 0.25 | 4.89 ± 0.39 | 301.5 | 0.0013 |  |

The final row gives means ± SEM across three equally weighted cultures and the mean difference (IL-17A minus control) from unrounded values. The two-sided exact permutation test used all eight within-pair label assignments without adjustment.
Primary processes arose from the soma. Secondary processes were direct branches ≥5 µm long. For secondary processes, Holm-adjusted *P* values for DIV4–14 include the pooled DIV2 comparison (*U* = 223.5, raw *P* = 0.1774, adjusted *P* = 0.710). One DIV4 control neuron with two secondary processes was absent from a second record. With 19 controls, the adjusted *P* value was 0.782. Dashes indicate no adjustment.
**Sensitivity analyses.** Including the omitted DIV2 neuron with four primary neurites gave *U* = 19.5 and *P* = 0.000064 (15 control, 16 treated). Two DIV7 records with 9 and 8 secondary processes were grouped by the treatment column despite a conflicting image label. Omitting both records left the medians at 8 in each group and the Holm-adjusted *P* value at 0.909.
Growth cones were counted *post hoc*. After an initial nonsignificant test, all neurons scored across three imaging sessions were included (Fig. 3E). The expanded comparison was exploratory. Its *P* value was not adjusted for the initial test. Dashes indicate unreported summaries.
Pooled Mann–Whitney *U* tests used a normal approximation with continuity and tie corrections. They did not account for clustering within cultures. *U* is reported for controls (Ctrl). SEM, standard error of the mean.

**Supplementary Table S2B.** Sholl intersections at DIV2 Fig. 3F. Control/IL-17A counts in cultures 1–3 were 12/15, 4/4 and 5/5 neurons, respectively (21/24 in total). Means and SEMs were calculated across three equally weighted culture preparations. The paired difference (Δ) is the mean of the three within-preparation differences (IL-17A minus control) calculated before rounding. **Paired analysis at DIV2 Sholl counts.** MAP2-positive neurite intersections were counted at 5 µm intervals from the soma center, excluding the origin. A duplicate control profile was counted once. Zeros were assigned outside each neuron’s sampled range in the main analysis. **Exact paired test.** Under the null hypothesis, treatment labels were exchangeable within preparations. The same assignment was used at all radii of a profile. The two-sided *P* value was the fraction of eight assignments with an absolute mean difference at least as large as observed (minimum *P* = 0.250). Each *P* value was multiplied by 21 and capped at 1 (Bonferroni correction). **Sensitivity analysis.** Sampled *n* counts neurons with measured values, including measured zeros. The last column uses only these neurons, with the same 21-radius correction. A dash indicates that fewer than three complete pairs were available. At 10 µm, omitting two unsampled controls reduced Δ from +2.83 to +2.64. **Proximal intersections.** All 45 neurons were sampled at every radius from 15 to 35 µm. At 15 µm, differences in cultures 1–3 (in the order used in Table S2A(ii)) were +3.35, +4.75 and +5.80 intersections, respectively.

| **Radius<br>(µm)** | **Control<br>mean ± SEM** | **IL-17A<br>mean ± SEM** | **Paired<br>Δ** | **Exact *P*<br>raw** | **Adjusted *P*<br>all neurons** | **Sampled *n*<br>Ctrl / IL-17A** | **Adjusted *P*<br>sampled only** |
|---|---|---|---|---|---|---|---|
| 5 | 0.00 ± 0.00 | 0.02 ± 0.02 | +0.02 | 1.000 | 1.000 | 0 / 1 | — |
| 10 | 2.77 ± 0.02 | 5.59 ± 0.73 | +2.83 | 0.250 | 1.000 | 19 / 24 | 1.000 |
| 15 | 3.99 ± 0.45 | 8.62 ± 1.01 | +4.63 | 0.250 | 1.000 | 21 / 24 | 1.000 |
| 20 | 4.42 ± 0.35 | 8.44 ± 0.80 | +4.02 | 0.250 | 1.000 | 21 / 24 | 1.000 |
| 25 | 3.90 ± 0.21 | 7.72 ± 1.04 | +3.82 | 0.250 | 1.000 | 21 / 24 | 1.000 |
| 30 | 3.66 ± 0.30 | 5.91 ± 0.65 | +2.24 | 0.250 | 1.000 | 21 / 24 | 1.000 |
| 35 | 2.73 ± 0.27 | 4.67 ± 0.77 | +1.94 | 0.250 | 1.000 | 21 / 24 | 1.000 |
| 40 | 2.31 ± 0.35 | 3.60 ± 0.70 | +1.29 | 0.500 | 1.000 | 18 / 22 | 1.000 |
| 45 | 1.56 ± 0.27 | 2.34 ± 0.73 | +0.78 | 0.500 | 1.000 | 18 / 20 | 1.000 |
| 50 | 1.40 ± 0.31 | 1.59 ± 0.33 | +0.19 | 0.750 | 1.000 | 17 / 17 | 1.000 |
| 55 | 1.13 ± 0.44 | 1.01 ± 0.26 | −0.12 | 0.750 | 1.000 | 13 / 14 | 1.000 |
| 60 | 1.37 ± 0.69 | 0.86 ± 0.20 | −0.51 | 0.500 | 1.000 | 12 / 13 | 1.000 |
| 65 | 0.51 ± 0.05 | 0.48 ± 0.04 | −0.03 | 1.000 | 1.000 | 10 / 10 | 1.000 |
| 70 | 0.42 ± 0.13 | 0.39 ± 0.08 | −0.03 | 1.000 | 1.000 | 7 / 9 | 1.000 |
| 75 | 0.36 ± 0.10 | 0.24 ± 0.13 | −0.12 | 0.750 | 1.000 | 6 / 7 | — |
| 80 | 0.26 ± 0.12 | 0.22 ± 0.12 | −0.04 | 1.000 | 1.000 | 4 / 5 | — |
| 85 | 0.19 ± 0.15 | 0.04 ± 0.04 | −0.15 | 1.000 | 1.000 | 3 / 2 | — |
| 90 | 0.11 ± 0.07 | 0.04 ± 0.04 | −0.07 | 1.000 | 1.000 | 2 / 2 | — |
| 95 | 0.11 ± 0.07 | 0.02 ± 0.02 | −0.09 | 0.500 | 1.000 | 2 / 1 | — |
| 100 | 0.03 ± 0.03 | 0.02 ± 0.02 | −0.01 | 1.000 | 1.000 | 1 / 1 | — |
| 105 | 0.03 ± 0.03 | 0.02 ± 0.02 | −0.01 | 1.000 | 1.000 | 1 / 1 | — |

**Supplementary Table S2B.** Sholl intersections at DIV4 Fig. 3G. Control, *n* = 20 neurons. IL-17A, *n* = 23 neurons. Bonferroni correction across 35 radii (5–175 µm). All 43 neurons were sampled at 15 and 20 µm. At each radius, the main analysis included zeros outside the sampled range and the sensitivity analysis included only measured counts.

| **Radius<br>(µm)** | **Control<br>mean ± SEM** | **IL-17A<br>mean ± SEM** | ***U*** | **Raw *P*** | **Adjusted *P*<br>all neurons** | **Sampled *n*<br>Ctrl / IL-17A** | **Adjusted *P*<br>sampled only** |
|---|---|---|---|---|---|---|---|
| 5 | 0.05 ± 0.05 | 0.00 ± 0.00 | 241.5 | 0.305 | 1.000 | 1 / 0 | — |
| 10 | 2.85 ± 0.36 | 3.74 ± 0.52 | 187.5 | 0.299 | 1.000 | 17 / 22 | 1.000 |
| 15 | 4.55 ± 0.35 | 6.96 ± 0.50 | 96 | 0.000937 | **0.0328** | 20 / 23 | **0.0328** |
| 20 | 4.50 ± 0.44 | 7.00 ± 0.50 | 94 | 0.000872 | **0.0305** | 20 / 23 | **0.0305** |
| 25 | 4.25 ± 0.40 | 6.43 ± 0.56 | 118.5 | 0.00644 | 0.225 | 20 / 23 | 0.225 |
| 30 | 3.95 ± 0.45 | 5.65 ± 0.59 | 146.5 | 0.0415 | 1.000 | 20 / 23 | 1.000 |
| 35 | 3.05 ± 0.37 | 4.96 ± 0.52 | 127.5 | 0.0122 | 0.426 | 20 / 23 | 0.426 |
| 40 | 2.50 ± 0.34 | 3.96 ± 0.50 | 147 | 0.0399 | 1.000 | 20 / 23 | 1.000 |
| 45 | 1.95 ± 0.29 | 3.35 ± 0.47 | 139 | 0.0222 | 0.778 | 20 / 23 | 0.778 |
| 50 | 1.60 ± 0.24 | 3.09 ± 0.51 | 136 | 0.0169 | 0.591 | 19 / 23 | 1.000 |
| 55 | 1.25 ± 0.20 | 2.43 ± 0.33 | 114 | 0.00238 | 0.0834 | 18 / 23 | 0.274 |
| 60 | 1.20 ± 0.21 | 2.09 ± 0.33 | 145 | 0.0248 | 0.869 | 17 / 22 | 1.000 |
| 65 | 1.10 ± 0.18 | 1.74 ± 0.29 | 169 | 0.0943 | 1.000 | 17 / 21 | 1.000 |
| 70 | 0.95 ± 0.14 | 1.65 ± 0.30 | 172.5 | 0.120 | 1.000 | 16 / 20 | 1.000 |
| 75 | 0.90 ± 0.14 | 1.39 ± 0.26 | 185 | 0.239 | 1.000 | 15 / 18 | 1.000 |
| 80 | 0.85 ± 0.15 | 1.13 ± 0.24 | 208.5 | 0.573 | 1.000 | 14 / 17 | 1.000 |
| 85 | 0.70 ± 0.18 | 1.04 ± 0.22 | 182 | 0.202 | 1.000 | 11 / 17 | 1.000 |
| 90 | 0.60 ± 0.13 | 1.13 ± 0.25 | 172 | 0.119 | 1.000 | 11 / 17 | 1.000 |
| 95 | 0.55 ± 0.14 | 0.70 ± 0.16 | 211 | 0.614 | 1.000 | 10 / 13 | 1.000 |
| 100 | 0.50 ± 0.14 | 0.70 ± 0.16 | 200.5 | 0.429 | 1.000 | 9 / 13 | 1.000 |
| 105 | 0.40 ± 0.13 | 0.52 ± 0.12 | 202.5 | 0.448 | 1.000 | 7 / 11 | 1.000 |
| 110 | 0.55 ± 0.22 | 0.52 ± 0.12 | 208.5 | 0.558 | 1.000 | 7 / 11 | 1.000 |
| 115 | 0.30 ± 0.13 | 0.52 ± 0.15 | 189.5 | 0.243 | 1.000 | 5 / 10 | 1.000 |
| 120 | 0.25 ± 0.12 | 0.48 ± 0.15 | 188 | 0.208 | 1.000 | 4 / 9 | 1.000 |
| 125 | 0.20 ± 0.09 | 0.35 ± 0.12 | 204 | 0.413 | 1.000 | 4 / 7 | 1.000 |
| 130 | 0.15 ± 0.08 | 0.35 ± 0.12 | 193 | 0.226 | 1.000 | 3 / 7 | 1.000 |
| 135 | 0.15 ± 0.08 | 0.30 ± 0.12 | 203 | 0.361 | 1.000 | 3 / 6 | 1.000 |
| 140 | 0.20 ± 0.12 | 0.26 ± 0.09 | 207.5 | 0.448 | 1.000 | 3 / 6 | 1.000 |
| 145 | 0.20 ± 0.12 | 0.26 ± 0.09 | 207.5 | 0.448 | 1.000 | 3 / 6 | 1.000 |
| 150 | 0.25 ± 0.20 | 0.26 ± 0.09 | 196 | 0.227 | 1.000 | 2 / 6 | 1.000 |
| 155 | 0.15 ± 0.11 | 0.22 ± 0.11 | 214 | 0.531 | 1.000 | 2 / 4 | 1.000 |
| 160 | 0.00 ± 0.00 | 0.13 ± 0.07 | 200 | 0.104 | 1.000 | 0 / 3 | — |
| 165 | 0.00 ± 0.00 | 0.13 ± 0.07 | 200 | 0.104 | 1.000 | 0 / 3 | — |
| 170 | 0.00 ± 0.00 | 0.04 ± 0.04 | 220 | 0.376 | 1.000 | 0 / 1 | — |
| 175 | 0.00 ± 0.00 | 0.04 ± 0.04 | 220 | 0.376 | 1.000 | 0 / 1 | — |

At DIV4, only 15 and 20 µm met the adjusted *P* < 0.05 threshold (bold). At 25 and 30 µm the adjusted *P* values were 0.225 and 1.000, respectively.
At DIV4–14, dendritic intersections were compared in pooled neurons at each radius (*U* for controls). Means and SEMs include zeros outside the sampled range. Sampled *n* counts neurons with measurements. A dash indicates no observations in one group.

**Supplementary Table S2B.** Sholl intersections at DIV7 Fig. 3H. Control, *n* = 24 neurons. IL-17A, *n* = 20 neurons. Bonferroni correction across 34 radii (5–170 µm). The main analysis includes 44 neurons at every radius. In the sensitivity analysis, sample sizes change with radius. The same correction for 34 comparisons applies to both analyses.

| **Radius<br>(µm)** | **Control<br>mean ± SEM** | **IL-17A<br>mean ± SEM** | ***U*** | **Raw *P*** | **Adjusted *P*<br>all neurons** | **Sampled *n*<br>Ctrl / IL-17A** | **Adjusted *P*<br>sampled only** |
|---|---|---|---|---|---|---|---|
| 5 | 0.04 ± 0.04 | 0.30 ± 0.13 | 189.5 | 0.0478 | 1.000 | 1 / 5 | 1.000 |
| 10 | 3.83 ± 0.35 | 5.15 ± 0.51 | 151.5 | 0.0356 | 1.000 | 23 / 20 | 1.000 |
| 15 | 6.29 ± 0.47 | 7.40 ± 0.60 | 181 | 0.163 | 1.000 | 24 / 20 | 1.000 |
| 20 | 7.04 ± 0.46 | 7.65 ± 0.48 | 212 | 0.512 | 1.000 | 24 / 20 | 1.000 |
| 25 | 7.25 ± 0.49 | 7.55 ± 0.52 | 199.5 | 0.338 | 1.000 | 24 / 20 | 1.000 |
| 30 | 6.79 ± 0.45 | 6.90 ± 0.48 | 227.5 | 0.774 | 1.000 | 24 / 20 | 1.000 |
| 35 | 5.46 ± 0.33 | 7.50 ± 0.76 | 157.5 | 0.0494 | 1.000 | 24 / 20 | 1.000 |
| 40 | 5.00 ± 0.34 | 7.25 ± 0.76 | 142.5 | 0.0204 | 0.693 | 24 / 20 | 0.693 |
| 45 | 4.83 ± 0.39 | 6.35 ± 0.61 | 163 | 0.0686 | 1.000 | 24 / 20 | 1.000 |
| 50 | 4.58 ± 0.37 | 6.15 ± 0.68 | 167 | 0.0835 | 1.000 | 24 / 20 | 1.000 |
| 55 | 4.08 ± 0.45 | 5.10 ± 0.64 | 188.5 | 0.224 | 1.000 | 22 / 20 | 1.000 |
| 60 | 3.67 ± 0.52 | 5.00 ± 0.73 | 182.5 | 0.175 | 1.000 | 22 / 20 | 1.000 |
| 65 | 3.04 ± 0.44 | 4.40 ± 0.66 | 174 | 0.118 | 1.000 | 22 / 20 | 1.000 |
| 70 | 2.54 ± 0.38 | 4.35 ± 0.79 | 160.5 | 0.0598 | 1.000 | 21 / 19 | 1.000 |
| 75 | 2.38 ± 0.41 | 3.75 ± 0.62 | 151.5 | 0.0347 | 1.000 | 21 / 19 | 1.000 |
| 80 | 1.92 ± 0.37 | 3.05 ± 0.48 | 154 | 0.0393 | 1.000 | 20 / 19 | 1.000 |
| 85 | 1.67 ± 0.36 | 3.05 ± 0.50 | 141 | 0.0176 | 0.599 | 18 / 19 | 1.000 |
| 90 | 1.54 ± 0.40 | 2.60 ± 0.48 | 153 | 0.0360 | 1.000 | 16 / 18 | 1.000 |
| 95 | 1.21 ± 0.33 | 2.85 ± 0.56 | 128.5 | 0.00727 | 0.247 | 13 / 18 | 1.000 |
| 100 | 1.17 ± 0.33 | 1.95 ± 0.44 | 173 | 0.103 | 1.000 | 12 / 15 | 1.000 |
| 105 | 0.88 ± 0.29 | 2.55 ± 0.73 | 160 | 0.0462 | 1.000 | 10 / 13 | 1.000 |
| 110 | 0.79 ± 0.28 | 1.90 ± 0.60 | 172 | 0.0871 | 1.000 | 10 / 12 | 1.000 |
| 115 | 0.83 ± 0.27 | 1.10 ± 0.33 | 214.5 | 0.517 | 1.000 | 10 / 10 | 1.000 |
| 120 | 0.62 ± 0.22 | 1.75 ± 1.03 | 200.5 | 0.299 | 1.000 | 8 / 10 | 1.000 |
| 125 | 0.50 ± 0.21 | 0.90 ± 0.32 | 199.5 | 0.269 | 1.000 | 7 / 9 | 1.000 |
| 130 | 0.42 ± 0.21 | 0.85 ± 0.33 | 202.5 | 0.265 | 1.000 | 5 / 7 | 1.000 |
| 135 | 0.33 ± 0.21 | 0.50 ± 0.21 | 202 | 0.209 | 1.000 | 3 / 6 | 1.000 |
| 140 | 0.29 ± 0.18 | 0.40 ± 0.18 | 213 | 0.353 | 1.000 | 3 / 5 | 1.000 |
| 145 | 0.21 ± 0.12 | 0.30 ± 0.13 | 213.5 | 0.361 | 1.000 | 3 / 5 | 1.000 |
| 150 | 0.08 ± 0.06 | 0.10 ± 0.07 | 236 | 0.868 | 1.000 | 2 / 2 | 1.000 |
| 155 | 0.08 ± 0.06 | 0.05 ± 0.05 | 248 | 0.686 | 1.000 | 2 / 1 | 1.000 |
| 160 | 0.08 ± 0.06 | 0.05 ± 0.05 | 248 | 0.686 | 1.000 | 2 / 1 | 1.000 |
| 165 | 0.08 ± 0.06 | 0.00 ± 0.00 | 260 | 0.203 | 1.000 | 2 / 0 | — |
| 170 | 0.04 ± 0.04 | 0.00 ± 0.00 | 250 | 0.386 | 1.000 | 1 / 0 | — |

The minimum adjusted *P* value in the main analysis was 0.247 at 95 µm. At this radius, 13 of 24 control and 18 of 20 IL-17A-treated neurons were sampled. When only measured counts were included, the adjusted *P* value was 1.000. No radius reached significance in either analysis.
The means, SEMs and *U* statistics include zeros assigned outside the sampled range. The last two columns exclude unsampled observations. A dash indicates that a group had no observations.

**Supplementary Table S2B.** Sholl intersections at DIV14 Fig. 3I. Control, *n* = 19 neurons. IL-17A, *n* = 22 neurons. Bonferroni correction across 48 radii (5–240 µm).

| **Radius<br>(µm)** | **Control<br>mean ± SEM** | **IL-17A<br>mean ± SEM** | ***U*** | **Raw *P*** | **Adjusted *P*<br>all neurons** | **Sampled *n*<br>Ctrl / IL-17A** | **Adjusted *P*<br>sampled only** |
|---|---|---|---|---|---|---|---|
| 5 | 0.11 ± 0.07 | 0.00 ± 0.00 | 231 | 0.132 | 1.000 | 2 / 0 | — |
| 10 | 3.84 ± 0.41 | 2.64 ± 0.38 | 287.5 | 0.0384 | 1.000 | 18 / 19 | 1.000 |
| 15 | 6.37 ± 0.42 | 6.50 ± 0.51 | 203.5 | 0.895 | 1.000 | 19 / 22 | 1.000 |
| 20 | 6.68 ± 0.48 | 7.73 ± 0.60 | 157 | 0.174 | 1.000 | 19 / 22 | 1.000 |
| 25 | 7.26 ± 0.51 | 7.68 ± 0.64 | 195.5 | 0.732 | 1.000 | 19 / 22 | 1.000 |
| 30 | 7.26 ± 0.55 | 8.27 ± 0.78 | 174 | 0.364 | 1.000 | 19 / 22 | 1.000 |
| 35 | 6.84 ± 0.53 | 8.59 ± 0.96 | 167 | 0.275 | 1.000 | 19 / 22 | 1.000 |
| 40 | 6.89 ± 0.65 | 8.36 ± 0.90 | 160 | 0.202 | 1.000 | 19 / 22 | 1.000 |
| 45 | 7.00 ± 0.79 | 8.73 ± 1.10 | 165 | 0.254 | 1.000 | 19 / 22 | 1.000 |
| 50 | 6.89 ± 0.83 | 9.14 ± 1.05 | 150 | 0.125 | 1.000 | 19 / 22 | 1.000 |
| 55 | 6.32 ± 0.69 | 9.68 ± 1.28 | 135.5 | 0.0551 | 1.000 | 19 / 22 | 1.000 |
| 60 | 6.11 ± 0.68 | 8.50 ± 1.01 | 148.5 | 0.115 | 1.000 | 19 / 22 | 1.000 |
| 65 | 5.74 ± 0.62 | 7.91 ± 0.86 | 138 | 0.0636 | 1.000 | 19 / 22 | 1.000 |
| 70 | 5.42 ± 0.59 | 8.36 ± 0.92 | 121.5 | 0.0225 | 1.000 | 19 / 22 | 1.000 |
| 75 | 5.32 ± 0.58 | 7.82 ± 0.90 | 136.5 | 0.0581 | 1.000 | 19 / 22 | 1.000 |
| 80 | 4.68 ± 0.56 | 7.64 ± 0.85 | 123.5 | 0.0253 | 1.000 | 19 / 22 | 1.000 |
| 85 | 4.68 ± 0.62 | 7.05 ± 0.87 | 139 | 0.0681 | 1.000 | 19 / 22 | 1.000 |
| 90 | 4.42 ± 0.66 | 6.50 ± 0.88 | 145.5 | 0.0976 | 1.000 | 19 / 22 | 1.000 |
| 95 | 4.00 ± 0.59 | 6.55 ± 0.81 | 128.5 | 0.0351 | 1.000 | 19 / 22 | 1.000 |
| 100 | 3.26 ± 0.49 | 5.64 ± 0.73 | 123 | 0.0237 | 1.000 | 19 / 22 | 1.000 |
| 105 | 3.26 ± 0.44 | 5.27 ± 0.66 | 128 | 0.0336 | 1.000 | 19 / 22 | 1.000 |
| 110 | 3.26 ± 0.71 | 5.36 ± 0.89 | 132 | 0.0437 | 1.000 | 18 / 20 | 0.602 |
| 115 | 2.68 ± 0.67 | 4.09 ± 0.62 | 137.5 | 0.0605 | 1.000 | 17 / 20 | 1.000 |
| 120 | 2.21 ± 0.40 | 4.09 ± 0.80 | 145 | 0.0936 | 1.000 | 15 / 19 | 1.000 |
| 125 | 2.00 ± 0.49 | 3.77 ± 0.76 | 140.5 | 0.0714 | 1.000 | 13 / 19 | 1.000 |
| 130 | 1.58 ± 0.35 | 3.27 ± 0.56 | 131.5 | 0.0408 | 1.000 | 13 / 18 | 1.000 |
| 135 | 1.21 ± 0.27 | 3.59 ± 0.70 | 115 | 0.0128 | 0.616 | 13 / 18 | 0.346 |
| 140 | 1.53 ± 0.49 | 2.55 ± 0.52 | 152.5 | 0.132 | 1.000 | 13 / 17 | 1.000 |
| 145 | 1.16 ± 0.28 | 2.86 ± 0.63 | 141.5 | 0.0707 | 1.000 | 13 / 17 | 1.000 |
| 150 | 1.00 ± 0.22 | 3.14 ± 0.75 | 137 | 0.0541 | 1.000 | 13 / 16 | 0.191 |
| 155 | 1.26 ± 0.39 | 2.41 ± 0.56 | 175 | 0.363 | 1.000 | 13 / 14 | 1.000 |
| 160 | 0.95 ± 0.22 | 1.91 ± 0.46 | 169 | 0.281 | 1.000 | 13 / 14 | 0.447 |
| 165 | 0.63 ± 0.16 | 1.73 ± 0.42 | 145 | 0.0800 | 1.000 | 10 / 14 | 0.487 |
| 170 | 0.47 ± 0.16 | 1.36 ± 0.31 | 136.5 | 0.0413 | 1.000 | 7 / 13 | 1.000 |
| 175 | 0.32 ± 0.13 | 1.36 ± 0.35 | 124.5 | 0.0148 | 0.711 | 5 / 13 | 1.000 |
| 180 | 0.26 ± 0.10 | 1.32 ± 0.39 | 139.5 | 0.0392 | 1.000 | 5 / 11 | 0.823 |
| 185 | 0.21 ± 0.10 | 1.23 ± 0.41 | 142 | 0.0389 | 1.000 | 4 / 10 | 0.824 |
| 190 | 0.21 ± 0.10 | 0.59 ± 0.18 | 167 | 0.175 | 1.000 | 4 / 9 | 1.000 |
| 195 | 0.26 ± 0.17 | 0.59 ± 0.17 | 157 | 0.0925 | 1.000 | 3 / 9 | 1.000 |
| 200 | 0.16 ± 0.09 | 0.77 ± 0.38 | 169.5 | 0.175 | 1.000 | 3 / 7 | 1.000 |
| 205 | 0.16 ± 0.12 | 0.23 ± 0.11 | 194 | 0.537 | 1.000 | 2 / 4 | 1.000 |
| 210 | 0.11 ± 0.11 | 0.32 ± 0.17 | 182.5 | 0.232 | 1.000 | 1 / 4 | 1.000 |
| 215 | 0.11 ± 0.11 | 0.18 ± 0.11 | 192.5 | 0.416 | 1.000 | 1 / 3 | 1.000 |
| 220 | 0.11 ± 0.11 | 0.23 ± 0.19 | 201 | 0.664 | 1.000 | 1 / 2 | 1.000 |
| 225 | 0.11 ± 0.11 | 0.14 ± 0.10 | 201.5 | 0.685 | 1.000 | 1 / 2 | 1.000 |
| 230 | 0.00 ± 0.00 | 0.14 ± 0.10 | 190 | 0.195 | 1.000 | 0 / 2 | — |
| 235 | 0.00 ± 0.00 | 0.23 ± 0.19 | 190 | 0.195 | 1.000 | 0 / 2 | — |
| 240 | 0.00 ± 0.00 | 0.05 ± 0.05 | 199.5 | 0.379 | 1.000 | 0 / 1 | — |

Only Fig. 3I required a maximum sampled radius of at least 100 µm in both groups (*post hoc* criterion). A duplicate IL-17A profile was counted once. The minimum adjusted *P* value was 0.616 at 135 µm.
The 100 µm criterion did not apply to primary or secondary process counts (Fig. 3J,M). The last two columns omit unsampled observations. A dash indicates that one group had no observations.

**Supplementary Table S2B.** Unfiltered DIV14 comparison. Original set. Control, *n* = 25 neurons. IL-17A, *n* = 27 neurons. Bonferroni correction for 48 radii (5–240 µm).

| **Radius<br>(µm)** | **Control<br>mean ± SEM** | **IL-17A<br>mean ± SEM** | ***U*** | **Raw *P*** | **Adjusted *P*<br>all neurons** | **Sampled *n*<br>Ctrl / IL-17A** | **Adjusted *P*<br>sampled only** |
|---|---|---|---|---|---|---|---|
| 5 | 0.12 ± 0.07 | 0.00 ± 0.00 | 378 | 0.0697 | 1.000 | 3 / 0 | — |
| 10 | 4.28 ± 0.38 | 2.67 ± 0.31 | 505.5 | 0.00184 | 0.0882 | 24 / 24 | 0.123 |
| 15 | 6.44 ± 0.38 | 6.15 ± 0.46 | 372 | 0.528 | 1.000 | 25 / 27 | 1.000 |
| 20 | 6.60 ± 0.46 | 7.48 ± 0.54 | 275 | 0.252 | 1.000 | 25 / 27 | 1.000 |
| 25 | 6.80 ± 0.47 | 7.74 ± 0.65 | 284 | 0.328 | 1.000 | 25 / 27 | 1.000 |
| 30 | 6.56 ± 0.55 | 8.07 ± 0.76 | 264.5 | 0.182 | 1.000 | 25 / 27 | 1.000 |
| 35 | 6.36 ± 0.53 | 8.33 ± 0.85 | 259.5 | 0.154 | 1.000 | 25 / 27 | 1.000 |
| 40 | 6.40 ± 0.60 | 8.33 ± 0.83 | 253 | 0.122 | 1.000 | 25 / 27 | 1.000 |
| 45 | 6.44 ± 0.70 | 8.22 ± 0.97 | 269.5 | 0.215 | 1.000 | 25 / 27 | 1.000 |
| 50 | 6.36 ± 0.72 | 7.81 ± 0.92 | 280 | 0.294 | 1.000 | 25 / 27 | 1.000 |
| 55 | 5.64 ± 0.61 | 8.63 ± 1.13 | 239.5 | 0.0727 | 1.000 | 25 / 27 | 1.000 |
| 60 | 5.36 ± 0.60 | 7.37 ± 0.97 | 273.5 | 0.243 | 1.000 | 25 / 27 | 1.000 |
| 65 | 4.96 ± 0.56 | 6.89 ± 0.85 | 248 | 0.102 | 1.000 | 25 / 26 | 1.000 |
| 70 | 4.56 ± 0.55 | 7.37 ± 0.92 | 224 | 0.0377 | 1.000 | 25 / 25 | 0.344 |
| 75 | 4.56 ± 0.52 | 6.63 ± 0.86 | 248 | 0.102 | 1.000 | 25 / 24 | 0.527 |
| 80 | 3.88 ± 0.52 | 6.93 ± 0.99 | 234.5 | 0.0590 | 1.000 | 24 / 24 | 0.413 |
| 85 | 3.80 ± 0.57 | 6.00 ± 0.87 | 246 | 0.0941 | 1.000 | 23 / 24 | 1.000 |
| 90 | 3.52 ± 0.60 | 5.37 ± 0.89 | 267.5 | 0.200 | 1.000 | 22 / 23 | 1.000 |
| 95 | 3.12 ± 0.55 | 5.37 ± 0.86 | 249.5 | 0.106 | 1.000 | 21 / 23 | 1.000 |
| 100 | 2.48 ± 0.47 | 4.81 ± 0.80 | 237 | 0.0644 | 1.000 | 19 / 23 | 1.000 |
| 105 | 2.48 ± 0.44 | 4.26 ± 0.68 | 247 | 0.0963 | 1.000 | 19 / 23 | 1.000 |
| 110 | 2.48 ± 0.61 | 4.44 ± 0.81 | 248.5 | 0.101 | 1.000 | 18 / 21 | 1.000 |
| 115 | 2.04 ± 0.56 | 3.56 ± 0.69 | 255 | 0.126 | 1.000 | 17 / 20 | 1.000 |
| 120 | 1.68 ± 0.36 | 3.48 ± 0.72 | 242 | 0.0755 | 1.000 | 15 / 20 | 1.000 |
| 125 | 1.52 ± 0.41 | 3.44 ± 0.93 | 254 | 0.116 | 1.000 | 13 / 19 | 1.000 |
| 130 | 1.20 ± 0.30 | 2.63 ± 0.53 | 241 | 0.0687 | 1.000 | 13 / 19 | 1.000 |
| 135 | 0.92 ± 0.23 | 2.85 ± 0.61 | 217.5 | 0.0232 | 1.000 | 13 / 19 | 1.000 |
| 140 | 1.16 ± 0.39 | 2.04 ± 0.45 | 255.5 | 0.118 | 1.000 | 13 / 18 | 1.000 |
| 145 | 0.88 ± 0.23 | 2.00 ± 0.46 | 249.5 | 0.0919 | 1.000 | 13 / 18 | 1.000 |
| 150 | 0.76 ± 0.19 | 2.37 ± 0.66 | 267 | 0.174 | 1.000 | 13 / 16 | 1.000 |
| 155 | 0.96 ± 0.31 | 2.00 ± 0.55 | 305 | 0.529 | 1.000 | 13 / 14 | 1.000 |
| 160 | 0.72 ± 0.19 | 1.59 ± 0.41 | 293 | 0.386 | 1.000 | 13 / 14 | 0.835 |
| 165 | 0.48 ± 0.13 | 1.41 ± 0.37 | 260.5 | 0.124 | 1.000 | 10 / 14 | 0.919 |
| 170 | 0.36 ± 0.13 | 1.07 ± 0.28 | 257.5 | 0.0904 | 1.000 | 7 / 12 | 1.000 |
| 175 | 0.24 ± 0.10 | 1.11 ± 0.32 | 250 | 0.0508 | 1.000 | 5 / 11 | 1.000 |
| 180 | 0.20 ± 0.08 | 0.96 ± 0.33 | 262.5 | 0.0871 | 1.000 | 5 / 10 | 1.000 |
| 185 | 0.16 ± 0.07 | 0.96 ± 0.35 | 263 | 0.0741 | 1.000 | 4 / 9 | 0.453 |
| 190 | 0.16 ± 0.07 | 0.44 ± 0.15 | 294 | 0.269 | 1.000 | 4 / 8 | 1.000 |
| 195 | 0.20 ± 0.13 | 0.52 ± 0.19 | 277 | 0.123 | 1.000 | 3 / 8 | 1.000 |
| 200 | 0.12 ± 0.07 | 0.41 ± 0.16 | 297 | 0.266 | 1.000 | 3 / 6 | 1.000 |
| 205 | 0.12 ± 0.09 | 0.22 ± 0.10 | 303.5 | 0.300 | 1.000 | 2 / 5 | 1.000 |
| 210 | 0.08 ± 0.08 | 0.33 ± 0.15 | 289 | 0.113 | 1.000 | 1 / 5 | 1.000 |
| 215 | 0.08 ± 0.08 | 0.15 ± 0.09 | 314.5 | 0.372 | 1.000 | 1 / 3 | 1.000 |
| 220 | 0.08 ± 0.08 | 0.19 ± 0.15 | 326 | 0.618 | 1.000 | 1 / 2 | 1.000 |
| 225 | 0.08 ± 0.08 | 0.11 ± 0.08 | 326.5 | 0.634 | 1.000 | 1 / 2 | 1.000 |
| 230 | 0.00 ± 0.00 | 0.11 ± 0.08 | 312.5 | 0.178 | 1.000 | 0 / 2 | — |
| 235 | 0.00 ± 0.00 | 0.19 ± 0.15 | 312.5 | 0.178 | 1.000 | 0 / 2 | — |
| 240 | 0.00 ± 0.00 | 0.04 ± 0.04 | 325 | 0.356 | 1.000 | 0 / 1 | — |

The unfiltered comparison yielded a minimum adjusted *P* value of 0.088 at 10 µm. The last two columns omit unsampled observations. A dash indicates that one group had no observations.
Of the original profiles, 19 control and 23 IL-17A profiles met the 100 µm criterion. For Fig. 3I, seven IL-17A profiles were revised and one was added. Two previously eligible IL-17A profiles were absent for undocumented reasons. A sensitivity analysis reinstating both original profiles (19 control and 24 IL-17A neurons) found no significant difference at any of 48 radii (minimum Bonferroni-adjusted *P* = 1.000).

**Supplementary Table S2C.**
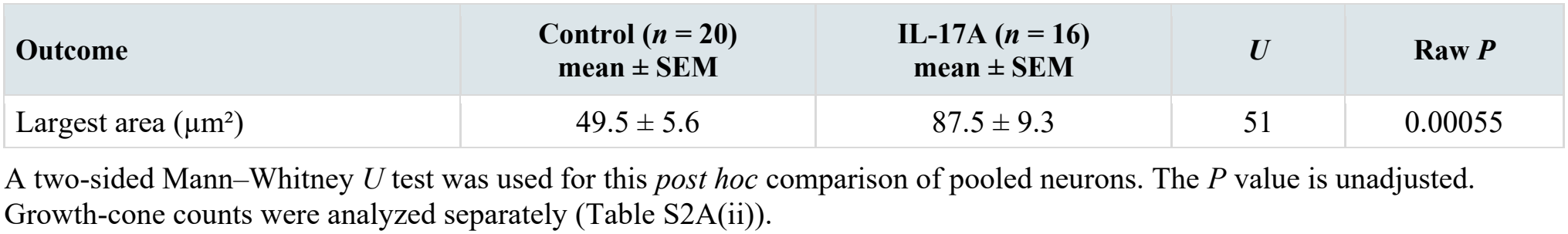
Largest growth cone at DIV2. The projected area of the largest F-actin-positive growth cone on each neuron was measured, including filopodia and lamellipodia. Each neuron contributed one measurement (Fig. 3D)

| **Outcome** | **Control (*n* = 20)<br>mean ± SEM** | **IL-17A (*n* = 16)<br>mean ± SEM** | ***U*** | **Raw *P*** |
|---|---|---|---|---|
| Largest area (µm<sup>2</sup>) | 49.5 ± 5.6 | 87.5 ± 9.3 | 51 | 0.00055 |

A two-sided Mann–Whitney *U* test was used for this *post hoc* comparison of pooled neurons. The *P* value is unadjusted. Growth-cone counts were analyzed separately (Table S2A(ii)).

**Supplementary Table S3.**
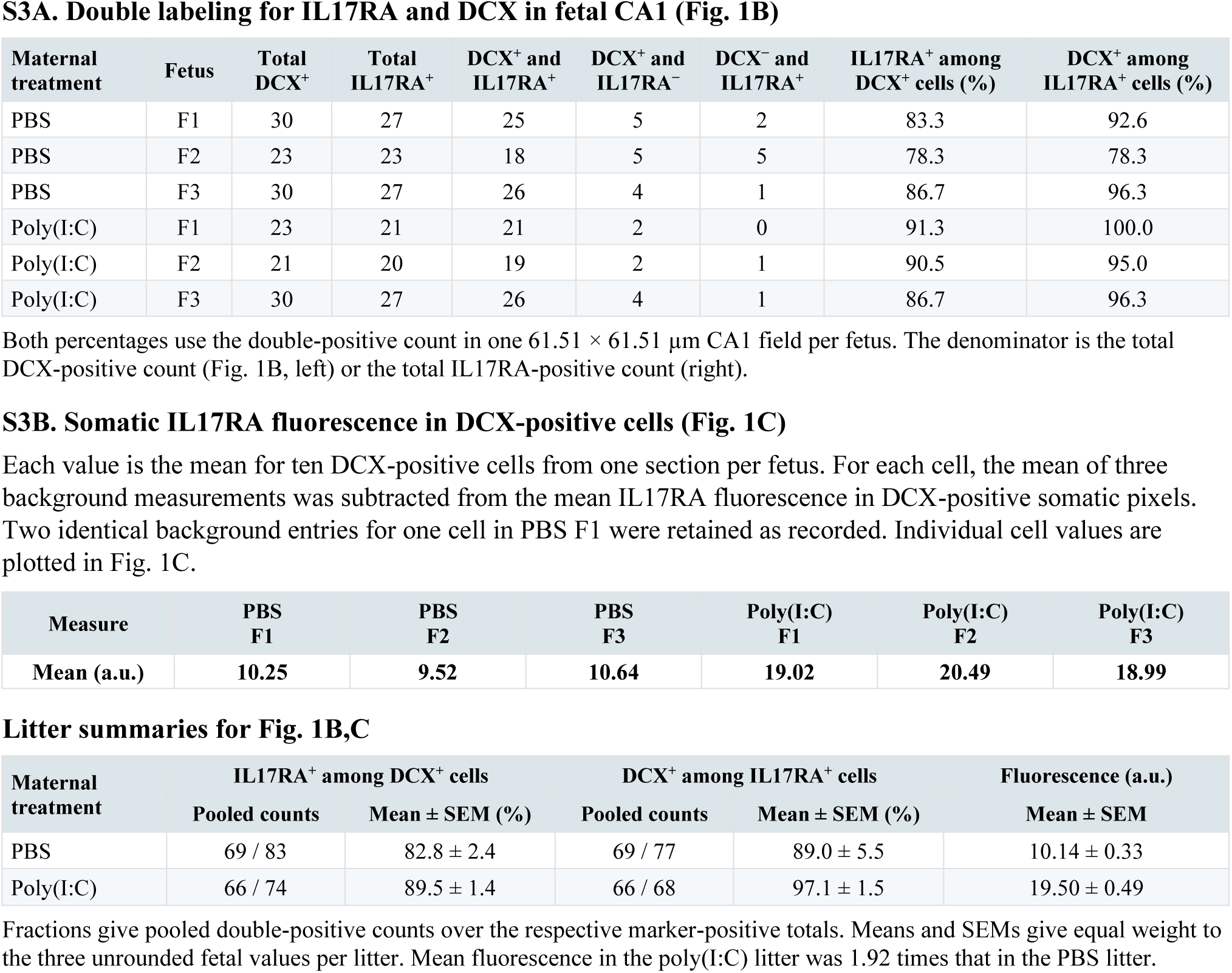
Fetal hippocampal CA1 at E18. Within each litter, F1–F3 denote the same three fetuses in S3A and S3B. With one dam per treatment, litter and treatment effects could not be separated. No between-group test was performed.

